# Lipophilic Ligand Architecture Controls Binding Mode Dynamics and Signaling at the β_2_-Adrenoceptor

**DOI:** 10.64898/2026.12.09.772294

**Authors:** Bahram Khashin, Marcel Bermudez

## Abstract

Biased agonism at G protein-coupled receptors (GPCRs) represents a promising strategy for the development of therapeutics with improved pharmacological profiles. However, the molecular mechanisms underlying ligand-dependent signaling preferences remain incompletely understood. At aminergic GPCRs, extended ligand-binding modes have previously been proposed to contribute to biased agonism by restricting binding pocket closure and thereby altering allosteric coupling. Herein, we investigated whether similar mechanisms contribute to β-arrestin-biased agonism at the β_2_-adrenoceptor. Using atomistic molecular dynamics simulations, dynamic pharmacophore analysis, and allosteric communication pathway analysis, we examined a series of agonists with distinct signaling profiles and incremental lipophilic modifications. Contrary to the previously proposed mechanism, lipophilic extensions of the investigated biased agonists enhanced ligand-binding mode stability while promoting more contracted binding pocket conformations. Further analysis revealed distinct hydrophobic interactions of an additional ethyl moiety shared by the biased agonists with residues F193^45·52^ and I169^4·61^. Engagement of the latter was further enhanced by additional lipophilic extensions, suggesting a cooperative contribution of these structural features to ligand–receptor interactions. These observations were accompanied by differences in allosteric communication pathways connecting the second extracellular and intracellular loops. Our findings suggest that specific ligand–receptor interactions and their consequences for long-range allosteric communication, rather than the overall extent of binding pocket closure, may contribute to biased agonism at the β_2_-adrenoceptor.

## 2 Introduction

G protein-coupled receptors (GPCRs) elicit complex signaling cascades in response to extracellular stimuli, such as the binding of agonists to their orthosteric binding pocket. Upon activation, GPCRs undergo conformational changes that facilitate the recruitment of intracellular binding partners, most notably G proteins of several families, each associated with distinct signaling characteristics. Given their involvement in nearly all physiological processes, GPCRs constitute the targets of approximately one-third of modern pharmaceutical drugs (Hauser et al., 2017; Sriram and Insel, 2018). One striking example of their clinical significance is the treatment of bronchial asthma, a chronic, inflammatory disease of the respiratory tract, in which GPCR-targeting drugs play a central and potentially life-saving role (Wendell et al., 2020). Specifically, β_2_-adrenoceptor agonists provide relief during broncho-constricting asthma attacks, or their prophylaxis, through relaxation of contracted pulmonary smooth muscle tissue (Sears and Lötvall, 2005; Rhoads et al., 2025). At the β_2_-adrenoceptor, a member of the aminergic class A GPCR family, this effect is mediated through recruitment of G proteins of the G_s_-family resulting in elevated cAMP levels.

Besides G proteins, many β_2_-adrenoceptor agonists also induce recruitment of β-arrestins, which act as scaffold proteins for other signaling cascades and modulate the function of GPCRs (Luttrell et al., 1999; DeWire et al., 2007; Littmann et al., 2015). At the β_2_-adrenoceptor, β-arrestin recruitment is implicated in receptor desensitization and trafficking, including receptor internalization, thereby reducing cellular responsiveness to subsequent β_2_-adrenergic stimuli (Ferguson et al., 1996; Goodman et al., 1996; Deshpande et al., 2008). This reduced responsiveness, termed tachyphylaxis, is a well-documented consequence of repeated β_2_-adrenoceptor agonist administration in asthma therapy (Salpeter et al., 2004; Walker et al., 2011). Early observations that partial agonists including salbutamol and salmeterol, induce less pronounced receptor internalization than full agonists suggested that partial agonism might represent a strategy to delay the onset of receptor desensitization (January et al., 1998; Charlton, 2009).

Another way to circumvent tachyphylaxis may lie in the concept of biased agonism, in which ligands preferentially activate distinct signaling pathways through the same receptor (Kenakin and Christopoulos, 2013; Smith et al., 2018; Kolb et al., 2022). Attenuating β-arrestin recruitment at β_2_-adrenoceptors while preserving full efficacy in G_s_-mediated bronchodilation could facilitate the development of bronchodilators with a reduced propensity to induce tachyphylaxis.

The tailored design of biased ligands, requires profound understanding of the underlying molecular mechanisms. At other aminergic GPCRs, so called extended binding modes have previously been proposed as a structural basis for the rational design for biased ligands (Bermudez and Bock, 2019; Bock and Bermudez, 2021). Such ligands showcased a core binding scaffold engaging the orthosteric binding pocket and a lipophilic extension moiety of varying size and length that face towards extracellular receptor regions. Studies at muscarinic acetylcholine receptors have demonstrated that modifications of these extended binding moieties can restrict extracellular conformational dynamics and constrain the signaling repertoire of the receptor (Bermudez et al., 2017; Holze et al., 2020). Similar observations have been reported for the 5-HT_**2**_B receptor, where extended binding modes of β-arrestin-biased ligands were associated with impaired binding pocket closure (Denzinger et al., 2020). Given the reciprocal allosteric coupling between the extracellular binding pocket and the intracellular transducer-binding interface, such ligand-induced conformational constraints have been proposed to restrict the accessibility of distinct intracellular receptor conformations, thereby favoring the recruitment and activation of specific signaling partners. Whether similar mechanisms contribute to biased agonism at all aminergic GPCRs remains to be elucidated.

To identify a suitable ligand series for investigating this question, we utilized the BiasDB, a database of biased GPCR ligands. Of particular interest were the functional studies of Drake and collegues, who characterized a structurally diverse set of β_2_-adrenoceptor ligands with respect to their β-arrestin and G_s_-protein signaling profiles. Among the investigated ligands, ethylnorepinephrine, isoetharine, and cyclopentylbutanephrine (CPB) were identified as β-arrestin/Gs-protein biased relative to the reference ligand isoproterenol (Drake et al., 2008). All three ligands share a common catechol-ethylamine scaffold with the physiological ligand norepinephrine. While isoetharine and CPB feature additional lipophilic extensions at their positively ionizable amino group in the form of isopropyl and cyclopentyl moieties, respectively, ethylnorepinephrine lacks such an extension at this position. Given that comparable extensions are also found among unbiased ligands, lipophilic extensions at the terminal amino group do not appear to be a distinguishing structural feature of β-arrestin-biased ligands here (Fig S1).

Comparison with the other ligands investigated by Drake et al. reveals a more distinctive structural feature: an ethyl moiety at the Cβ-position relative to the hydroxyl group. These observations suggest that the positioning of lipophilic extensions, rather than their mere presence, may constitute a chemical determinant of biased agonism at the β_2_-adrenoceptor. To investigate the molecular basis of this potential relationship in ethylnorepinephrine, isoetharine, and CPB, we employed molecular dynamics simulations to characterize the effects of these lipophilic extensions on ligand dynamics and receptor allostery, using the physiological ligand norepinephrine as an unbiased comparator.

## 3 Methods

### 3.1 Molecular docking

For molecular docking the crystal structure of human truncated β_2_-adrenoceptor in complex with salmeterol and NB71 (PDB: 6MXT) was used (Masureel et al., 2018). The structure was prepared in Molecular Operating Environment (MOE2020.0901). NB71 (chain N), the endolysin sequence (chain A, residues 0-162), co-resolved waters, ions and lipid components were removed. Residue numbering was changed to a continuous numbering matching the uniprot sequence of human β_2_-adrenoceptor (Fig. S2). Missing residue E62^12.48^ (E1062 in original numbering scheme) was modelled, system was protonated and charged using OPLS-AA forcefield to eliminate forcefield error in MD simulations. Docking was performed in MOE using General Docking. The binding site was defined as all residues within 5Å of the saligenin-ethylamine moiety of the co-resolved ligand salmeterol. For each ligand 50 placements were obtained with triangle matcher and refined to 20 poses with rigid receptor, applying default scoring functions. Poses were selected based on known binding poses of catechol-ethylamine β_2_-adrenoceptor agonists (Ring et al., 2013; Yang et al., 2021). Selected binding poses in addition to surrounding pocket residues were minimized with OPLS-AA forcefield to resolve steric clashes.

### 3.2 MD simulations and analysis

Systems for MD simulations were prepared in Maestro (Schrödinger 2022-1) from ligand-receptor complexes obtained from molecular docking in Molecular Operating Environment (MOE202.0901). MD simulations were performed using Desmond with the OPLS_2005 force field. The systems were solvated with SPC water, supplemented with 0.15 M NaCl and subjected to the default relaxation protocol prior to production runs. Production simulations were conducted for 500 ns in the NPT ensemble at 300 K and 1.01325 bar. Temperature and pressure were controlled using Nosé-Hoover thermostat with a relaxation time of 1.0 ps and the Martyna–Tobias–Klein barostat with a relaxation time of 2.0 ps, respectively. Trajectory coordinates were recorded every 500 ps, capturing 1000 frames per simulation. Ten independent replicate simulations were performed for each system containing norepinephrine, ethylnorepinephrine, isoetharine and CPB. For comparison, additional systems comprising the apo receptor and complexes with epinephrine, isoproterenol, methylnorepinephrine, and protokylol were simulated in three independent replicates.

Trajectories were visually inspected and analyzed, including C_α_-distances, in Visual Molecular Dynamics (VMD 1.9.3) (Humphrey et al., 1996). Ligand receptor interactions were analyzed as dynamic pharmacophores (*Dynophores*) using the DynophoreApp (Sydow, 2015; Bock et al., 2016), incorporating the entire trajectory of each simulation. Pharmacophoric features and their corresponding receptor interaction partners were identified in each trajectory frame using the default LigandScout feature definitions (Wolber and Langer, 2005). Interaction frequencies were determined from the occurrence of individual ligand pharmacophore features with their respective receptor interaction partners over the trajectory (Tab. S1-8). Allosteric communication pathways were computed with MD-Path 1.1.0 (Doering et al., 2025) incorporating all ten independent replicate simulations per system.

Prior to analysis, the first 50ns (100 frames) of each trajectory were discarded to minimize contributions from the initial structural adjustment observed as an increase in protein RMSD during the early production phase. Molecular graphics were created with UCSF ChimeraX (Pettersen et al., 2021).

## 4 Results

To investigate ligand dynamics and their effects on receptor conformation, we performed unbiased all-atom molecular dynamics (MD) simulations of our primary ligand series comprising norepinephrine, ethylnorepinephrine, isoetharine, and CPB. Where appropriate, these analyses were complemented by investigations of the remaining catechol derivatives characterized by Drake et al., namely epinephrine, methylnorepinephrine, isoproterenol, and protokylol (Fig. S.1).

We first sought to characterize the binding modes and dynamic interaction profiles of these ligands within the orthosteric binding pocket of the β_2_-adrenoceptor. The binding modes for these ligands, obtained through molecular docking into the crystal structure of β_2_-adrenoceptor bound to salmeterol (PDB: 6MXT), show a conserved arrangement (Fig. 1), in which the shared catechol-ethylamine scaffold is positioned deep inside the binding pocket, forming key interactions to serine-rich TM5, N312^7.39^, D113^3.32^. The ethyl-moiety of the biased ligands faces towards a subpocket formed by hydrophobic residues of TM3 and ECL2, most notably F193^45.52^. The lipophilic bulk moieties of CPB and isoetharine face outwards of the core binding pocket towards a hydrophobic region constituted of residues of TM2, TM3 and TM7, extending the binding mode of these ligands to more extracellular parts of the pocket.

**Figure 1.**
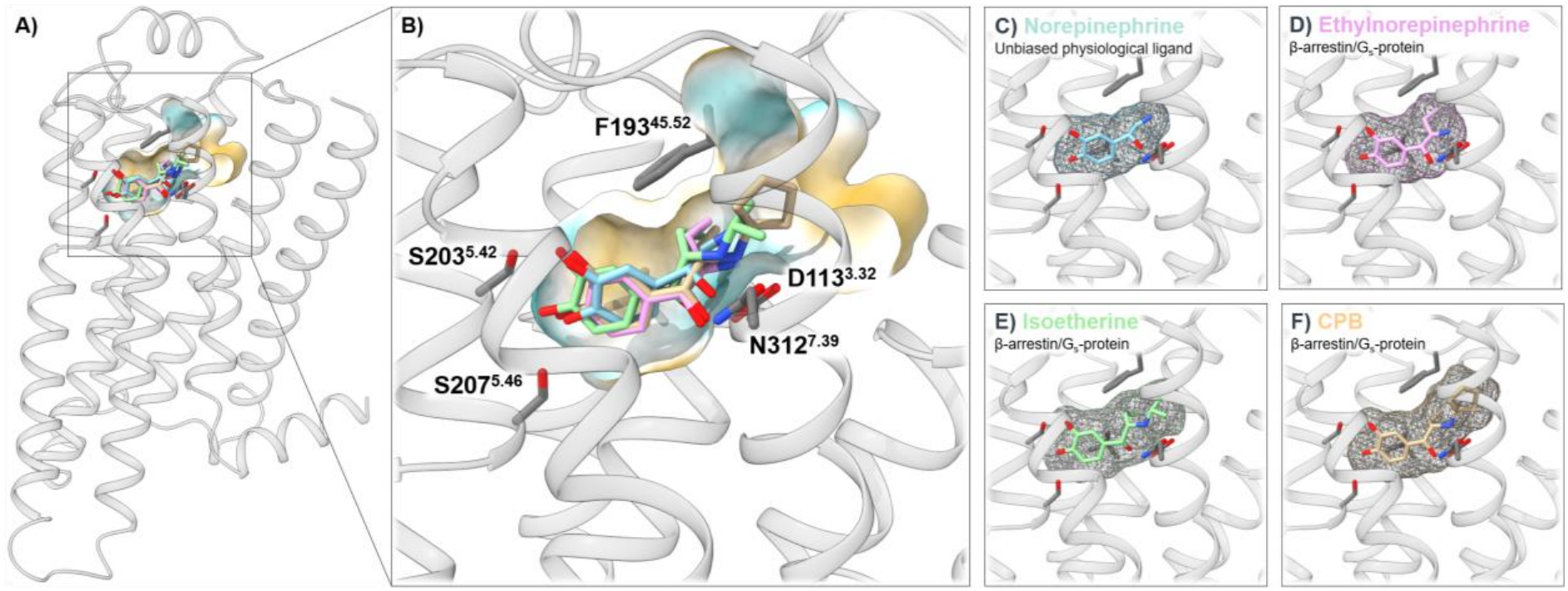
Norepinephrine and β-arrestin biased ligands share a conserved binding mode. Superposition of the docked poses for Norepinephrine (cyan), Ethylnorepinephrine (pink), Isoetharine (pale green), Cyclopentylbutanephrine (beige) and binding pocket surface colored by lipophilicity (blue: hydrophilic regions; orange: lipophilic regions) in full receptor view (A) and binding pocket view (B). Binding modes were obtained through docking into the resolved structure of β2-Adrenoceptor (PDB: 6MXT). Ligand molecular surfaces shown in wireframe depictions reveal for biased ligands an increased lipophilic bulk introduced by shared ethyl-moiety (D-F) and the extended binding moieties (E-F) compared to Norepinephrine (C).

Dynamic pharmacophores (d*ynophores*) revealed that lipophilic engagement with F193^45.52^ is more frequent for the biased ligands through their ethyl moiety. In comparison, norepinephrine, which lacks the beforementioned ethyl group only engages in lipophilic contacts with F193^45.52^ through its catechol-scaffold, but with reduced feature occurrence (Fig. 2 A-D, Fig. S3-6). Interestingly, for methylnorepinephrine, which differs from ethylnorepinephrine only in the length of the lipophilic substituent at C_β_-position, no engagement to F193^45.52^ was observed through either its methyl group or the catechol scaffold (Fig. S7). Of particular interest in this context is that methylnorepinephrine was identified as an unbiased ligand by Drake et al. Similarly, epinephrine and reference ligand isoproterenol do not indicate hydrophobic contacts to F193^45.52^ in the *dynophores* (Fig. S8-9).

**Figure 2.**
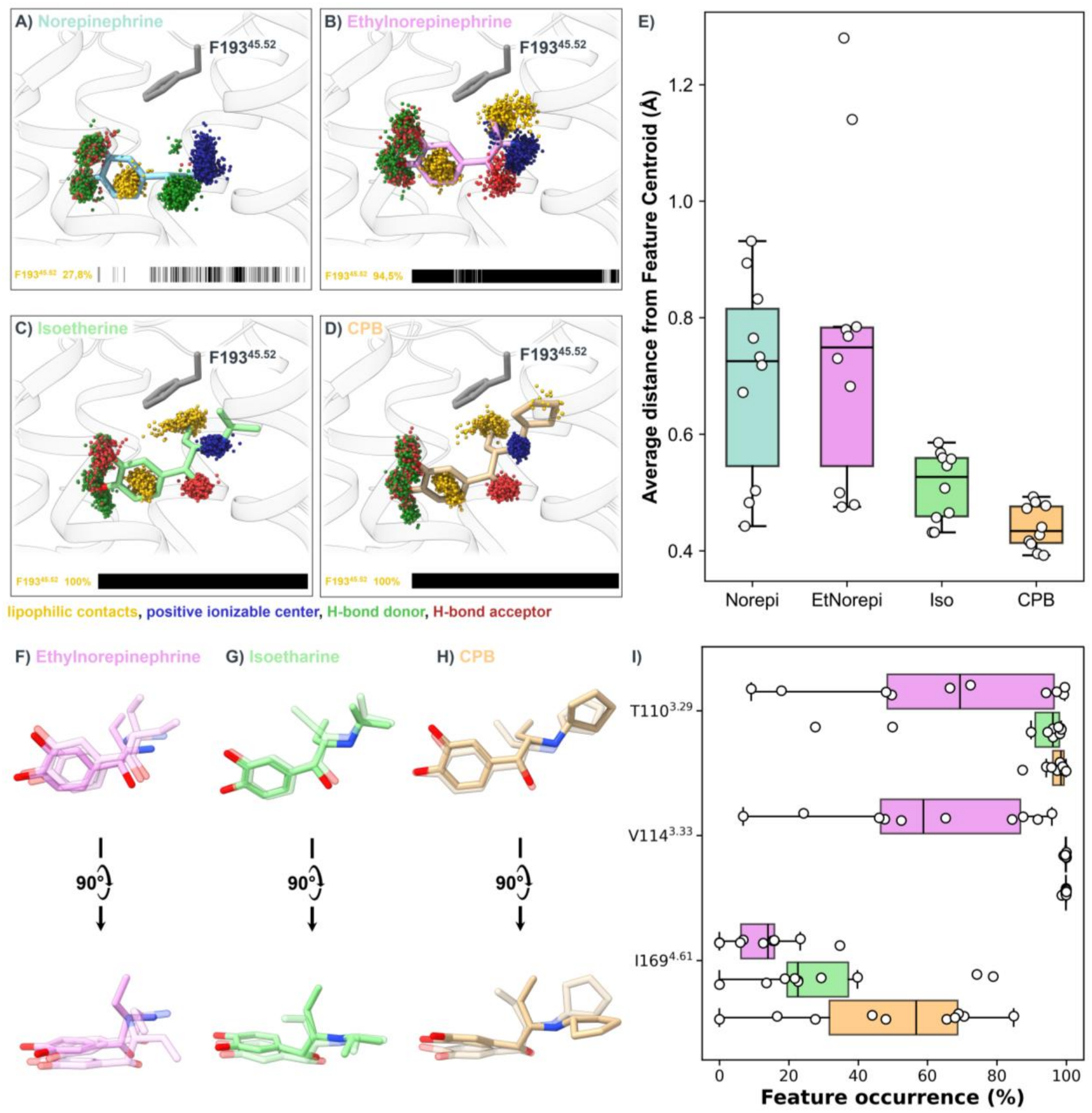
Ligand dynamics and interactions with binding pocket residues are altered by binding mode extensions. Representative dynamic pharmacophore (*Dynophores*) and frame wise feature occurrence for hydrophobic interaction to F193^45.52^ in the form of barcode for (A) Norepinephrine, (B) Ethylnorepinephrine, (C) Isoetharine and (D) Cyclopentylbutanephrine. For norepinephrine hydrophobic interaction of catechol-scaffold to F193^45.52^ is shown, and for biased ligands that of ethyl moiety to F193^45.52^. HBD4 was removed for all ligands for clearer vision of PI feature and HBD3 for ethylnorepinephrine, isoetharine and cyclopentylbutanephrine. (E) Average distance from PI feature centroid [Å] for all ten independent replicate simulations. (F-H) Ligand superposition images of biased ligands. Majority conformation is shown in full opacity, subpopulations are shown with 50% opacity. (I) Feature occurrence of ethyl moiety to other hydrophobic binding pocket residues. *Boxplots*: Boxes indicate the 25th–75th percentiles, center lines indicate the median, and whiskers extend to the most extreme values within 1.5x interquartile range. Points represent individual MD simulations.

It is apparent from the *dynophores*, that in CPB and isoetharine the ligands’ binding mode is stabilized by the presence of the lipophilic extension moieties compared to norepinephrine and ethylnorepinephrine, evident by the spatial distribution of the positive ionizable feature formed by the amine group (Fig. 2 E). The cyclopentyl extension in CPB provides the largest stabilization of this feature in our ligand set. Interestingly, efficient binding mode stabilization is already achieved with smaller lipophilic extensions. Compared to norepinephrine, epinephrine demonstrates larger spatial stabilization of its positive ionizable feature, likely driven by the additional *N*-methyl group. Notably, the much larger extension in protokylol, does not enhance this feature’s stability beyond that of epinephrine, indicating that this effect is already efficient with small and locally bulky extensions (Fig. S10-11). Furthermore, stabilization of this position seems to mostly derive from the lipophilic extension at the amine group, as isoproterenol and isoetharine, sharing the same isopropyl extension and only differing in the ethyl moiety, showcase similar spatial distributions of this feature.

The stabilizing influence of the lipophilic extensions at the amino group further extends to the ethyl moiety, as reflected in its restricted conformational ensemble in isoetharine and CPB. In simulations with these two ligands, the ethyl moiety predominantly retains its orientation from the initial docked pose with some occasional rotation to face towards hydrophobic regions of TM4, a behavior more frequently observed for CPB. In contrast, the ethyl moiety of ethylnorepinephrine additionally adopts orientations towards TM1 and TM7, occasionally undergoing a complete rotation (Fig. 2 F-H). These latter rotations were not observed in any of the ten independent MD replicates for CPB and isoetharine, for whom it is plausible to assume that the presence of the lipophilic extension sterically hinders such motions. The high flexibility of the ethyl moiety in ethylnorepinephrine furthermore appears to weaken hydrophobic interactions to T110^3.29^, V114^3.33^ and I169^4.61^ which are more frequent in isoetharine and CPB (Fig. 2 I). Interaction occurrence to the latter residue seems to furthermore increase with size of lipophilic bulk extending the ligand’s binding mode. A hydrophobic interaction to I169^4.61^ was not determined for norepinephrine (Tab. S1).

To assess how differences in ligand-binding mode stability affect binding pocket contraction, we measured C_α_-distances between residues of TM2, TM3, TM7, and ECL2 at four ascending layers of the binding pocket (Fig. 3A-D). The layers were defined relative to the position of the positive ionizable amino group, with layer 1 located deeper in the receptor core, layer 2 at the same level as the ligand’s nitrogen, and layers 3 and 4 at more extracellular positions. While layer 3 characterizes contraction of the extracellular transmembrane region, layer 4 additionally accounts for the contribution of ECL2 to binding pocket closure. With the exception of layer 1, the ligands promoted two distinct conformational states: a less contracted state characterized by larger inter-residue C_α_-distances and a more contracted state characterized by smaller distances. Across all four layers, ethylnorepinephrine and norepinephrine favored the less constricted binding pocket conformations more frequently than isoetharine and CPB. Furthermore, the less contracted states observed with ethylnorepinephrine and norepinephrine exhibited greater inter-residue C_α_-distances, compared to corresponding states observed with isoetharine and CPB.

**Figure 3.**
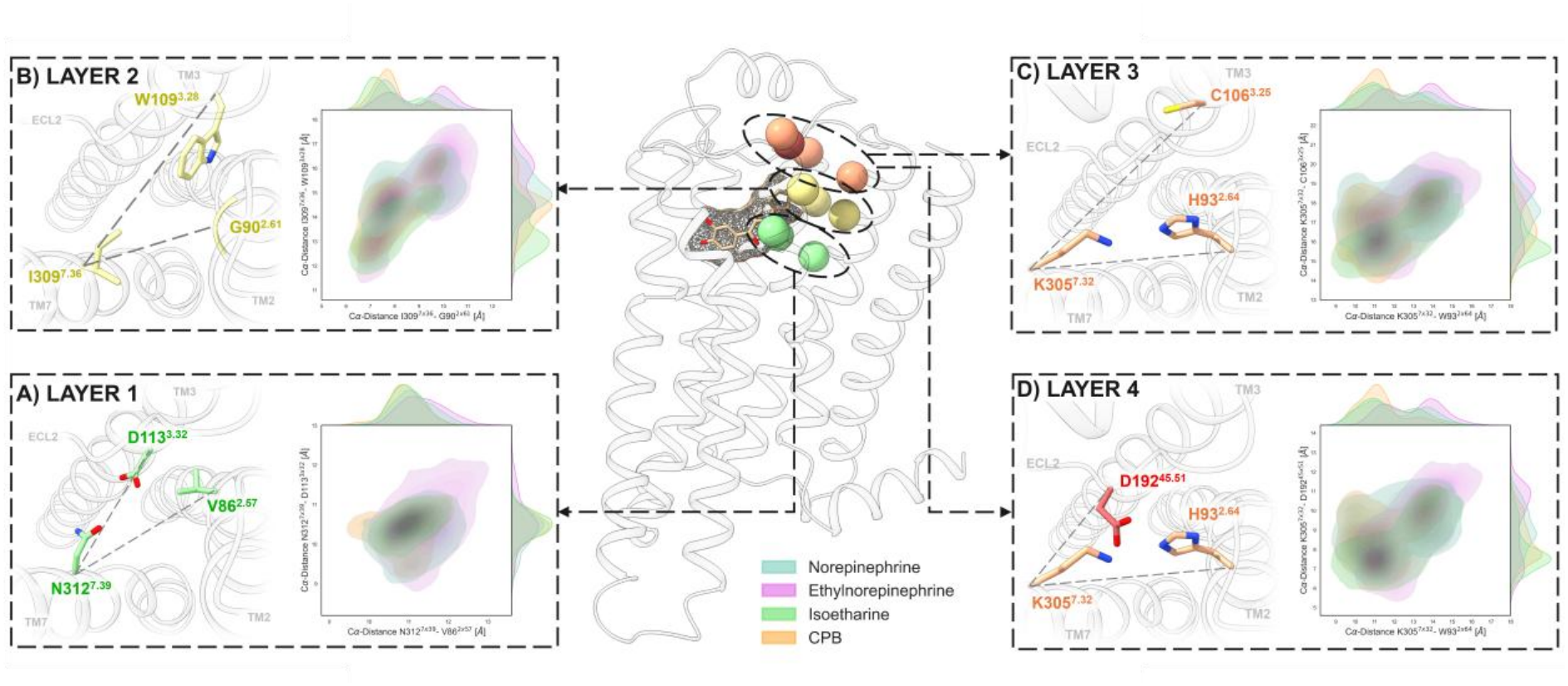
Binding pocket contractility is enhanced by presence of lipophilic extensions. The analyzed binding pocket region is constituted of TM2, TM3 and TM7 and ECL2. Layers were assigned relative to position of lipophilic extension moiety. A) Layer 1 analyzes the contractility of the binding pocket region below the lipophilic extension moiety, expressed in C_α_-distances N312^7.39^-D113^3.32^ and N312^7.39^-V86^2.57^. B) Layer 2 analyzes the contractility of the binding pocket region at the same height of the lipophilic extension moiety, expressed in distances I309^7.36^-W109^3.28^ and I309^7.36^-G90^2.61^. C) Layer 3 analyzes the contractility of the extracellular binding pocket region above the lipophilic extension moiety, expressed in distances K305^7.32^-C106^3.25^ and K305^7.32^-H93^2.64^. D) Layer 4 analyzes the extracellular closure of the binding pocket region above the lipophilic extension moiety informed by ECL2, expressed in distances K305^7.32^-D192^45.51^ and K305^7.32^-H93^2.64^. Distances were calculated with VMD 1.9.3 throughout the MD simulations and analyzed as joint distributions. Frames from all independent replicate simulations were pooled for each ligand, and the resulting conformational distributions were visualized using two-dimensional kernel density estimation (KDE). One-dimensional marginal KDEs show the corresponding individual distance distributions.

These findings contrast with previous reports at other aminergic GPCRs showing that extended ligands promote more expanded binding pocket conformations (Bermudez et al., 2017; Denzinger et al., 2020; Holze et al., 2020). Consistent with these earlier observations, however, protokylol, which possesses the largest lipophilic extension among the ligands investigated here, exhibited the least contracted binding pocket conformation (Fig. S12), despite also displaying a stable ligand binding mode. Together, these observations suggest that the effects of lipophilic extensions on binding pocket contraction depend on their ability to stabilize the ligand-binding mode, but are also size-dependent. Smaller lipophilic extensions may enhance binding mode stability and thereby facilitate the adoption of more contracted binding pocket conformations. Conversely, the larger translational mobility of ligands lacking such extensions may necessitate continuous conformational adaptation of the surrounding binding pocket residues, favoring less contracted conformations. However, as demonstrated by protokylol, larger lipophilic extensions may promote more expanded binding pocket conformations despite similarly restricting ligand mobility. Thus, while increased binding mode stability may favor pocket contraction for ligands with smaller lipophilic extensions, the steric requirements imposed by larger extensions may counteract this effect. Importantly, the absence of β-arrestin/G_s_ signaling-bias for protokylol suggests that neither the presence of lipophilic extensions nor their effects on binding pocket geometry alone are sufficient to explain the observed signaling bias.

In order to analyze allosteric communication within the receptor, we employed MD-Path, which identifies putative allosteric communication pathways based on correlated dihedral angle motions in MD trajectories. This analysis revealed two major clusters of communication pathways linking extracellular regions to the intracellular site (Fig. S13). Especially, a pathway cluster connecting ECL2 and ICL2 is of note, as it seems to be altered by the frequency of engagement towards both F193^45.52^ and I169^4.61^ (Fig. 4). In norepinephrine and ethylnorepinephrine, that do not or only infrequently engage with I169^4.61^, this pathway cluster dominantly routes through TM3. The relevance of this pathway cluster for the overall allosteric communication for ethylnorepinephrine is also demonstrably higher, indicated by the differences in radius of this cluster. Isoetharine and CPB, which engage more frequently with I169^4.61^ through their conformationally restricted ethyl moiety, showcase an altered route of allosteric communication between ECL2 and ICL2, predominantly traversing TM4. This pathway cluster is also noticeably more relevant in CPB compared to isoetharine. Interestingly, this pathway is of lower relevance for allosteric communication in isoetharine-bound systems, compared to ethylnorepinephrine. Simultaneously, in both ethylnorepinephrine and CPB, the other pathway cluster’s contribution is depreciated, compared to their respective counterparts, norepinephrine and isoetharine. This shift in pathway relevance correlates with the rank order of bias factors determined by Drake et al, where CPB was the most biased agonist, followed by ethylnorepinephrine and isoetharine. It is therefore tempting to speculate whether the preferential utilization of one allosteric communication network at the expense of the other constitutes a molecular signature of the magnitude of the observed bias. We furthermore quantified the involvement of conserved class A GPCR activation motifs in the allosteric communication. PIF motif involvement depreciates in order of β-arrestin recruitment efficacy, whereas NPxxY motif contribution depreciates in order of bias factor. The opposite was observed for DRY motif contribution, which increases in involvement with β-arrestin recruitment efficacy with CPB showcasing a steep incline of involvement compared to second highest isoetharine (Fig. S14).

**Figure 4.**
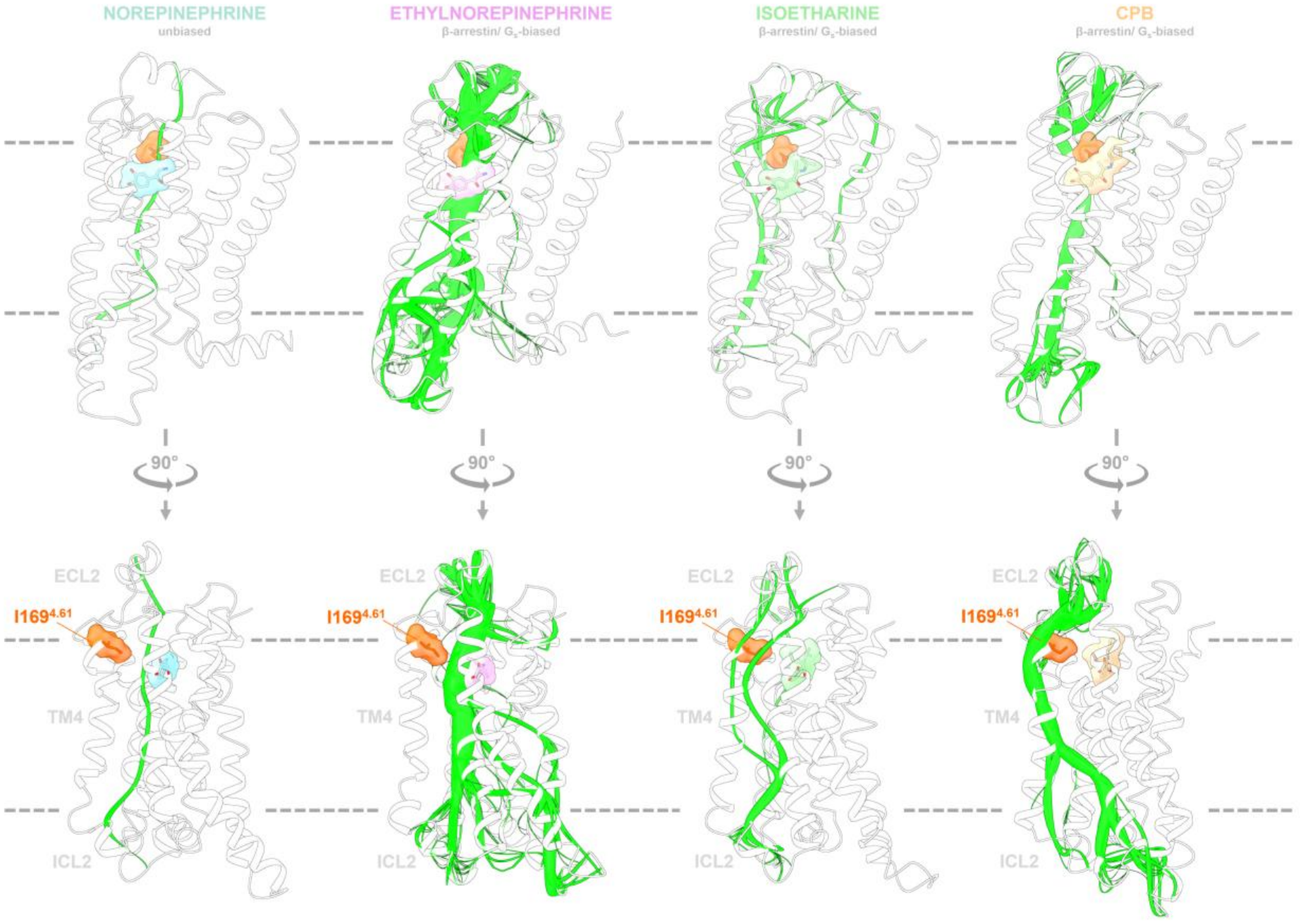
Allosteric communication pathways connecting ECL2 and ICL2 showcase diverted routes. Pictured in green is the allosteric communication pathway cluster connecting ECL2 and ICL2 for every system in receptor front view and side view. Snapshot of receptor and ligands, shown with molecular surface, of 100^th^ frame is displayed. For clarity, pathways with radius smaller than 30% of maximum radius observed per *MD-Path* run were removed. Likewise, the second pathway cluster is not displayed, but can be reviewed in supplementary material. I169^4.61^, colored orange, is shown with molecular surface.

## 5 Discussion

Our comparative analysis of a set of β-arrestin/G_s_-biased ligands and the unbiased physiological agonist norepinephrine at the β_2_-adrenoceptor revealed distinct differences in ligand-binding modes, binding pocket dynamics, and allosteric communication associated with the presence and size of lipophilic extensions and an additional ethyl moiety. Previous studies have proposed that lipophilic extensions of the ligand scaffold contribute to biased signaling by promoting more expanded binding pocket conformations. However, this mechanism could not fully explain our observations. While the smaller lipophilic extensions of CPB and isoetharine enhanced ligand-binding mode stability, presumably by restricting translational mobility, they were associated with more contracted, rather than expanded binding pocket conformations. In contrast, protokylol, which possesses the largest lipophilic extension among the investigated ligands, exhibited the least contracted binding pocket despite similarly displaying a stable ligand-binding mode. These findings suggest that alterations in local binding pocket geometry associated with extended ligand-binding modes alone cannot account for the observed signaling bias at the β_2_-adrenoceptor.

Nevertheless, comparison of the reported signaling efficacies highlights the functional relevance of these structural modifications. Ethylnorepinephrine, differing from norepinephrine only in the additional ethyl moiety, exhibits substantially greater β-arrestin recruitment efficacy while retaining comparable efficacy in cAMP assays. Among the biased ligands, CPB and isoetharine exhibit similarly increased efficacies for cAMP elevation, whereas β-arrestin recruitment efficacy follows the rank order CPB > isoetharine > ethylnorepinephrine. This pathway profile appears to reflect the presence and size of the additional lipophilic extensions. The increased binding mode stability of CPB and isoetharine may contribute to their greater efficacy in both the cAMP and β-arrestin signaling pathways compared with norepinephrine and ethylnorepinephrine. By constraining the ligands’ conformational ensemble and facilitating more persistent interactions within the orthosteric binding pocket, these extensions may favor receptor conformations that support efficient activation of both pathways. Thus, while lipophilic extensions may contribute to agonist efficacy through stabilization of the ligand-binding mode, their influence on binding pocket contraction appears insufficient to explain the observed signaling preferences.

Given the gradual increase in β-arrestin recruitment efficacy associated with the introduction of the ethyl moiety in ethylnorepinephrine, we subsequently focused on this structural feature and its influence on hydrophobic interactions within the orthosteric binding pocket, particularly with F193^45.52^ and I169^4.61^. Notably, our analysis revealed that the lipophilic extensions of CPB and isoetharine further enhanced the engagement of the ethyl moiety with I169^4.61^, suggesting a cooperative contribution of these structural features to ligand-receptor interactions. This indicates that the lipophilic extensions may influence signaling, not only through their effects on ligand mobility and binding pocket geometry but also by promoting specific interactions involving the ethyl moiety. Such changes in local ligand-receptor contacts may affect the propagation of allosteric coupling towards intracellular receptor regions. Consistent with this possibility, our analysis revealed differences in allosteric communication pathway clusters connecting the second extracellular loop (ECL2) and the second intracellular loop (ICL2), suggesting a potential relationship between altered hydrophobic engagement and receptor-wide communication networks.

The relevance of the conserved hydrophobic residue at position 45.52 to preferential β-arrestin recruitment has previously been demonstrated across other aminergic GPCRs, including dopamine D_**2**_ and serotonin receptors (Wacker et al., 2017; McCorvy et al., 2018). At the β_2_-adrenoceptor, the relevance of this position is further supported by mutagenesis studies demonstrating a preferential impairment of β-arrestin-coupling upon alanine substitution of F193^45.52^ (Ippolito et al., 2022). Our findings suggest that the positioning of lipophilic substituents and their influence on interactions with F193^45.52^ and I169^4.61^, may be more relevant to the observed signaling bias, than the overall extent of binding pocket expansion.

Taken together, our findings indicate that the molecular mechanisms underlying signaling efficacy and bias depend on specific ligand receptor interactions and should therefore be investigated on a receptor and even ligand-specific basis. This notion is supported by recent findings by Thomas et al. and Taterra and Bermudez (unpublished), highlighting the diversity of molecular mechanisms underlying signaling preferences, even among closely related receptors, or within a single receptor (Thomas et al., 2026). Although further experimental validation is required, our results highlight the importance of considering both, local ligand receptor interactions and their consequences for long-range allosteric communication. More broadly, they demonstrate the value of atomistic MD simulations and allosteric communication analyses for identifying structural and dynamic features that may underlie ligand-dependent signaling behavior at GPCRs.

## 8 Author Contributions

BK: Investigation, Methodology, Formal analysis, Data curation, Software, Validation, Visualization, Writing – original draft, Writing – review & editing. MB: Conceptualization, Funding acquisition, Project administration, Resources, Supervision, Writing – review & editing.

## 10 Acknowledgments

We gratefully thank Marvin Taterra for his guidance in the analysis of allosteric communication.

Custom Python scripts employed in this study were partially developed with the assistance of generative artificial intelligence (ChatGPT, OpenAI, San Francisco, CA, USA; GPT-5).

## 11 Data Availability Statement

The datasets generated and analyzed for this study can be found in the Zenodo repository at https://doi.org/10.5281/zenodo.24596141.

