## Supplementary Information for "Lipophilic Ligand Architecture Controls Binding Mode Dynamics and Signaling at the β_2_-Adrenoceptor"

frontiers

for

***Correspondence:**
corresponding author
m.bermudez@uni-muenster.de

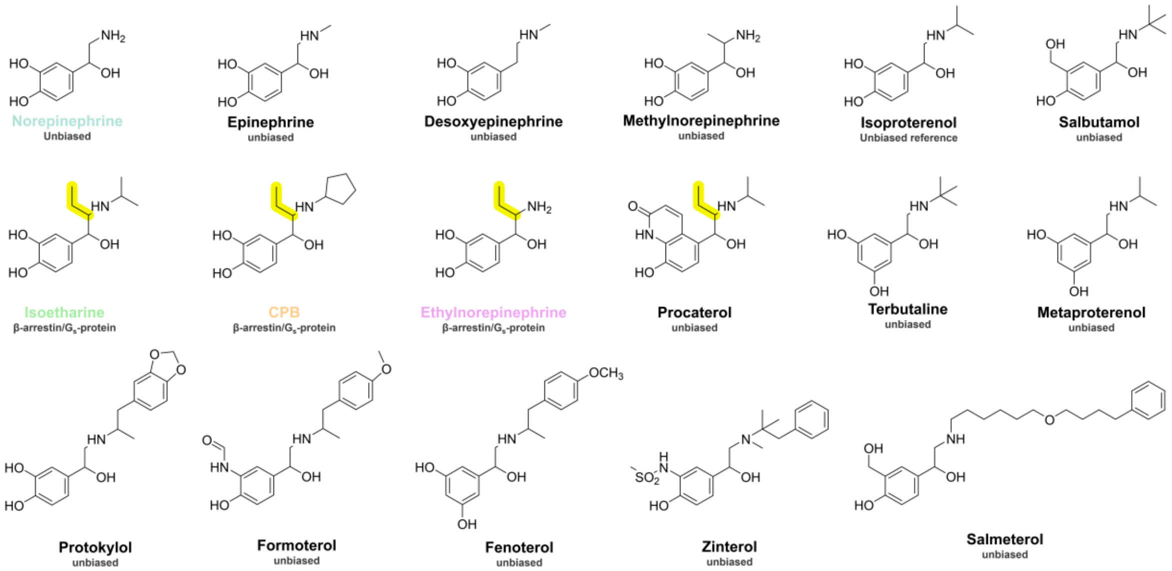



**Supplementary Figure 1. Overview of ligands analyzed by Drake et al and their biased profile.** Ethyl moiety is highlighted in yellow.

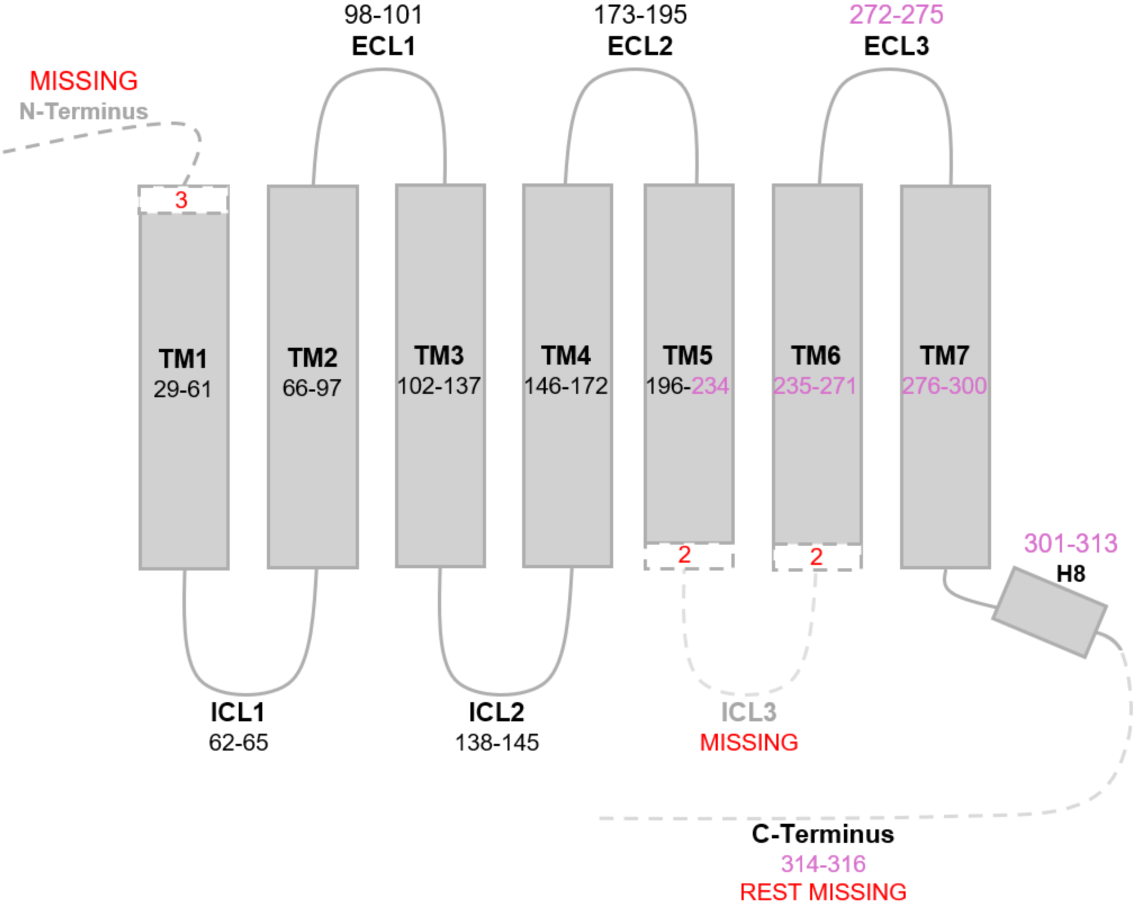


**Supplementary Figure 2. Residue mapping of β2-adrenoceptor system constructed from crystal structure of truncated β2-adrenoceptor (PDB: 6MXT) for molecular modeling.** Original RCSB database entry resolved the structure of a truncated β2AR construct, where ICL3 was removed and truncated TM5 and TM6 were fused. Residue numbering was altered from original PDB numbering to a continuous numbering scheme that is aligned to the uni-prot sequence numbering. Red indicates missing structural elements in physiological structure of human β2-adrenoceptor; purple indicates residue numbering, not aligned with uniprot sequence of β2AR due to truncated TM5 and TM6 and missing ICL3.

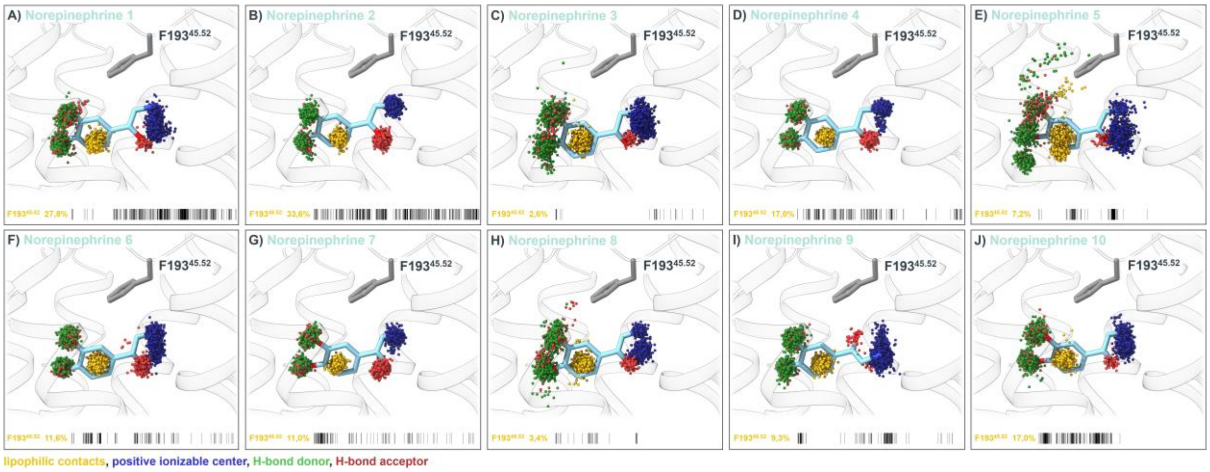


**Supplementary Figure 3. Dynophores of Norepinephrine.** Representative frame of ligand conformation is shown. HBD3 and HBD4 were removed for clearer vison of HBA3 and PI (view feature definition in Tab. S1). Receptor conformation is shown as conformation of first frame of simulation. Hydrophobic interaction occurrence of catechol and F19345.42 is shown here. Molecular graphics were created with UCSF ChimeraX, developed by the Resource for Biocomputing, Visualization, and Informatics at the University of California, San Francisco

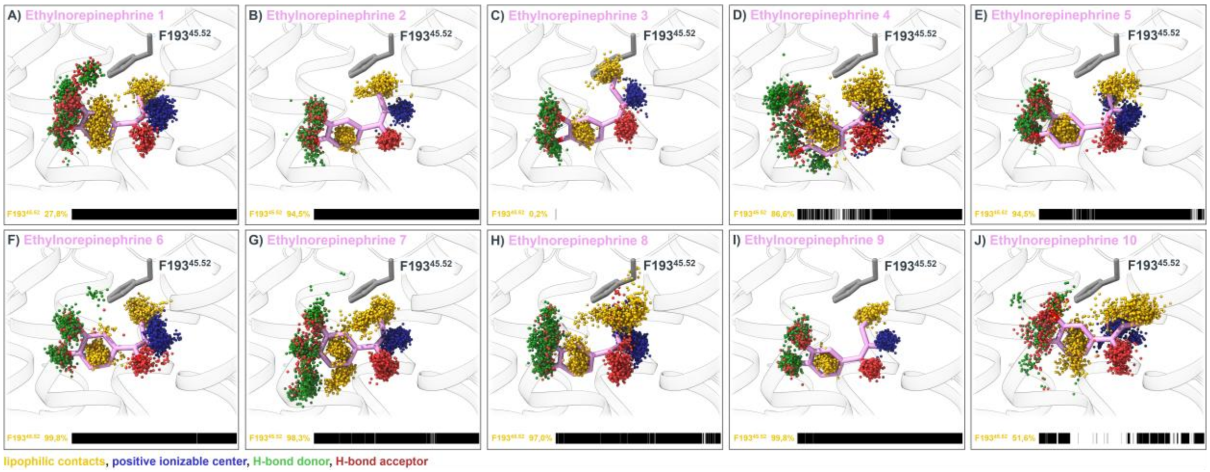


**Supplementary Figure 4. Dynophores of Ethylnorepinephrine.** Representative frame of ligand conformation is shown. HBD3 and HBD4 were removed for clearer vison of HBA3 and PI (view feature definition in Tab. S5). Receptor conformation is shown as conformation of first frame of simulation. Hydrophobic interaction occurrence of ethyl moiety and F19345.42 is shown here. Molecular graphics were created with UCSF ChimeraX, developed by the Resource for Biocomputing, Visualization, and Informatics at the University of California, San Francisco

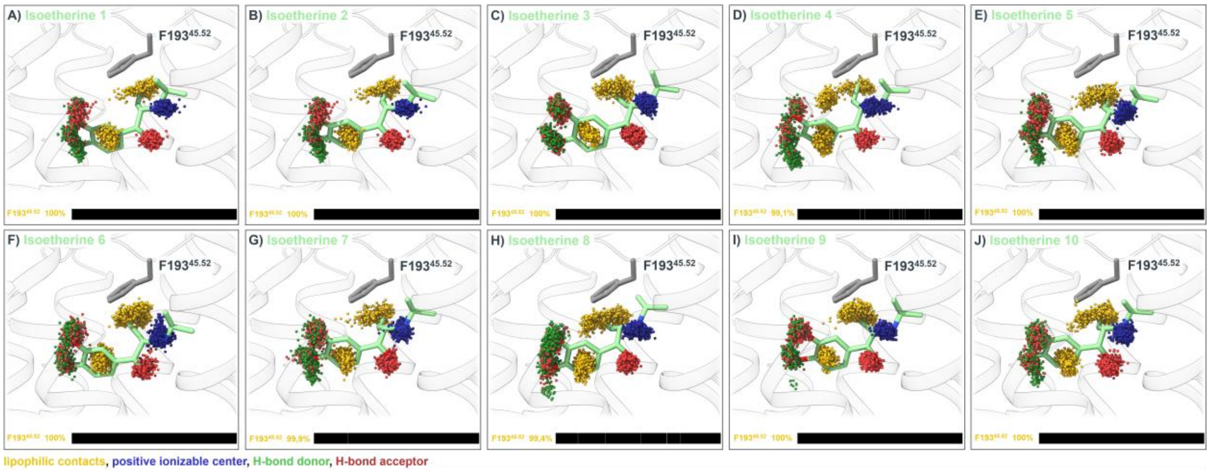


**Supplementary Figure 5. Dynophores of Isoetharine.** Representative frame of ligand conformation is shown. HBD3 and HBD4 were removed for clearer vison of HBA3 and PI (view feature definition in Tab. S6). Receptor conformation is shown as conformation of first frame of simulation. Hydrophobic interaction occurrence of ethyl moiety and F19345.42 is shown here. Molecular graphics were created with UCSF ChimeraX, developed by the Resource for Biocomputing, Visualization, and Informatics at the University of California, San Francisco

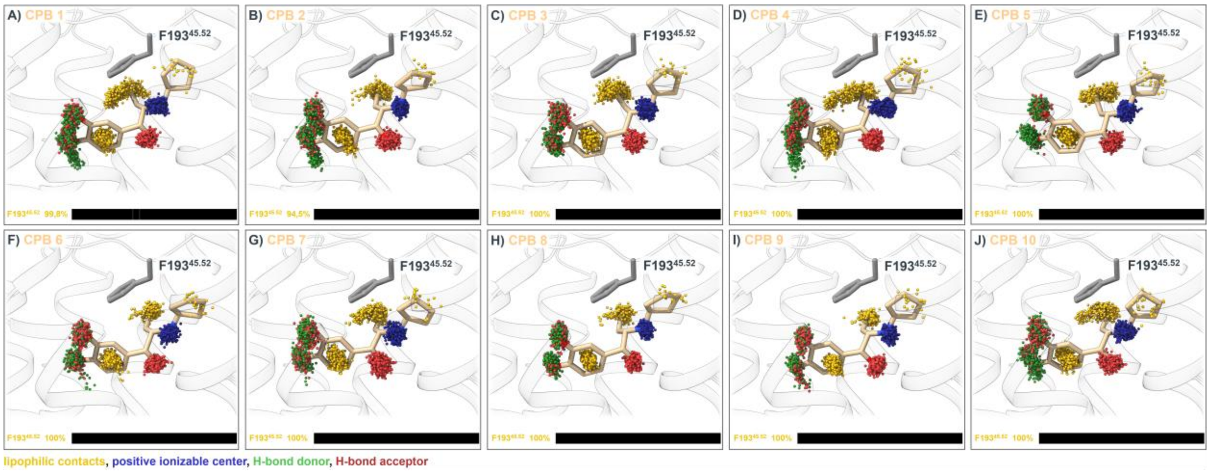


**Supplementary Figure 6. Dynophores of Cyclopentylbutanephrine.** Representative frame of ligand conformation is shown. HBD3 and HBD4 were removed for clearer vison of HBA3 and PI (view feature definition in Tab. S7). Receptor conformation is shown as conformation of first frame of simulation. Hydrophobic interaction occurrence of ethyl moiety and F19345.42 is shown here. Molecular graphics were created with UCSF ChimeraX, developed by the Resource for Biocomputing, Visualization, and Informatics at the University of California, San Francisco

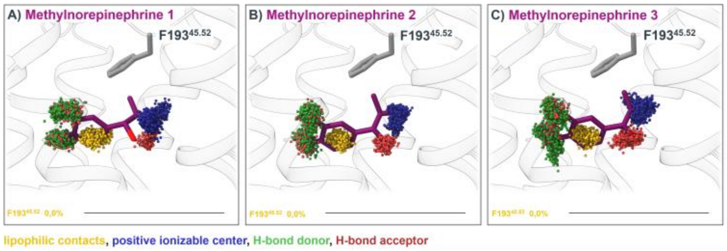


**Supplementary Figure 7. Dynophores of Methylnorepinephrine.** Representative frame of ligand conformation is shown. HBD3 and HBD4 were removed for clearer vison of HBA3 and PI (view feature definition in Tab. S4). Receptor conformation is shown as conformation of first frame of simulation. Hydrophobic interaction occurrence of catechol and F19345.42 is shown here. Molecular graphics were created with UCSF ChimeraX, developed by the Resource for Biocomputing, Visualization, and Informatics at the University of California, San Francisco

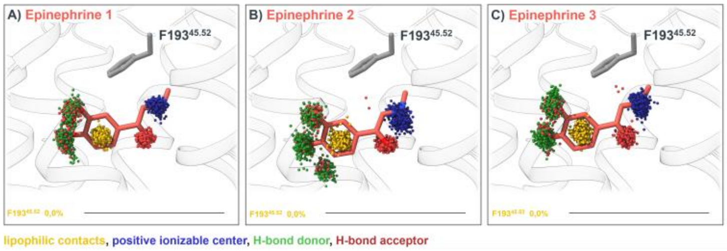


**Supplementary Figure 8. Dynophores of Epinephrine.** Representative frame of ligand conformation is shown. HBD3 and HBD4 were removed for clearer vison of HBA3 and PI (view feature definition in Tab. S2). Receptor conformation is shown as conformation of first frame of simulation. Hydrophobic interaction occurrence of catechol and F19345.42 is shown here. Molecular graphics were created with UCSF ChimeraX, developed by the Resource for Biocomputing, Visualization, and Informatics at the University of California, San Francisco

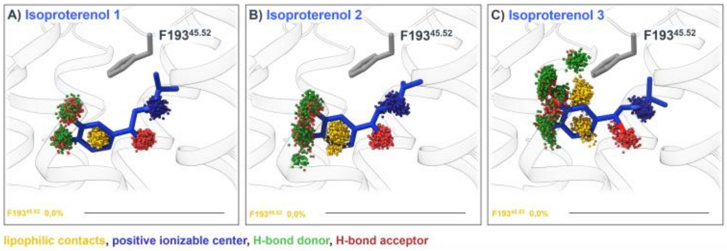


**Supplementary Figure 9. Dynophores of Isoproterenol.** Representative frame of ligand conformation is shown. HBD3 and HBD4 were removed for clearer vison of HBA3 and PI (view feature definition in Tab. S3). Receptor conformation is shown as conformation of first frame of simulation. Hydrophobic interaction occurrence of catechol and F19345.42 is shown here. Molecular graphics were created with UCSF ChimeraX, developed by the Resource for Biocomputing, Visualization, and Informatics at the University of California, San Francisco

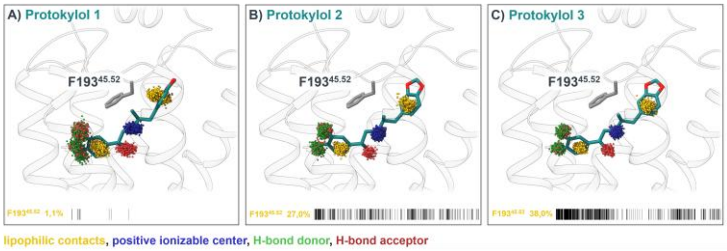


**Supplementary Figure 10. Dynophores of Protokylol.** Representative frame of ligand conformation is shown. HBD3 and HBD4 were removed for clearer vison of HBA3 and PI (view feature definition in Tab. S8). Receptor conformation is shown as conformation of first frame of simulation. Hydrophobic interaction occurrence of catechol and F19345.42 is shown here. Molecular graphics were created with UCSF ChimeraX, developed by the Resource for Biocomputing, Visualization, and Informatics at the University of California, San Francisco

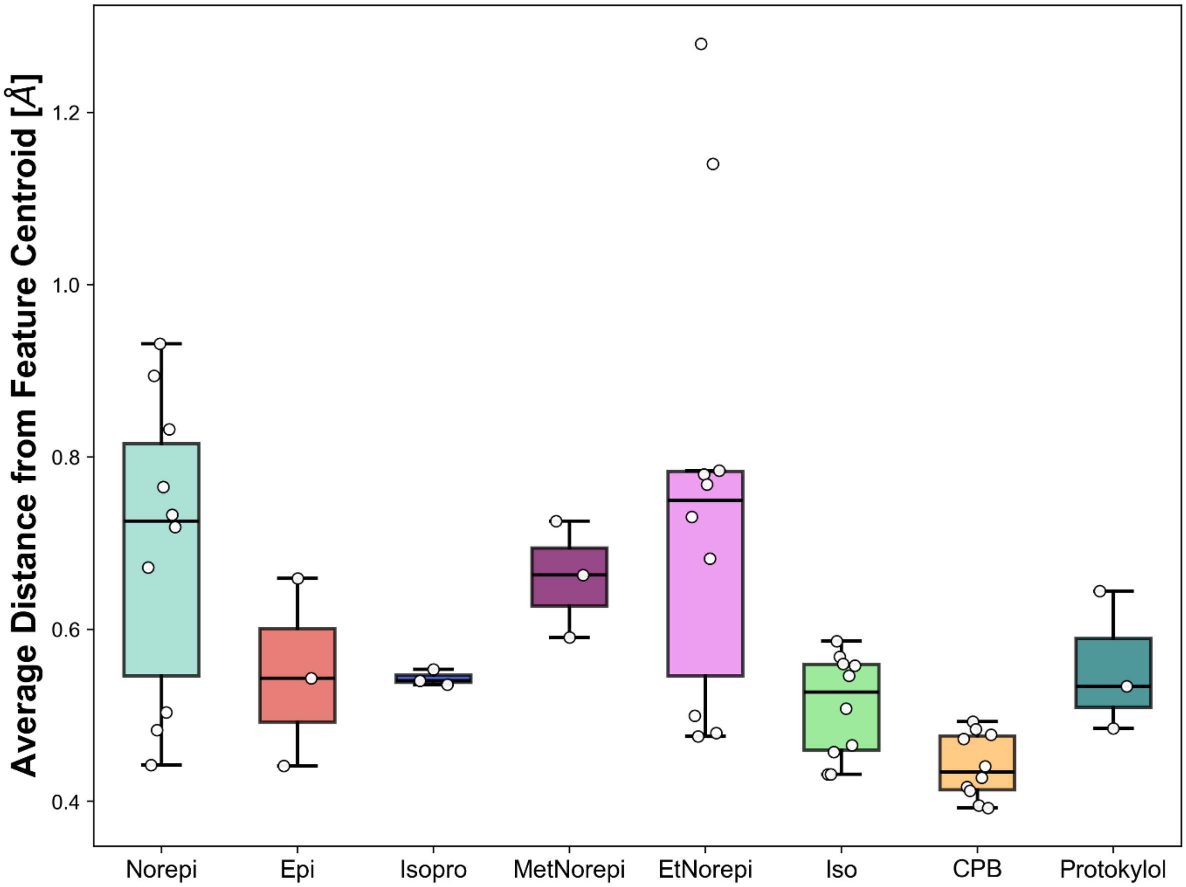


**Supplementary Figure 11. Average distance from feature centroid [Å] for all independent replicate simulations.** Norepi = Norepinephrine; Epi = Epinephrine; Isopro = Isoproterenol; MetNorepi = Methylnorepinephrine; EtNorepi = Ethylnorepinephrine; Iso = Isoetharine; CPB = Cyclopentylbutanephrine; Protokylol = Protokylol. Boxplots: Boxes indicate the 25th–75th percentiles, center lines indicate the median, and whiskers extend to the most extreme values within 1.5x interquartile range. Points represent individual MD simulations.

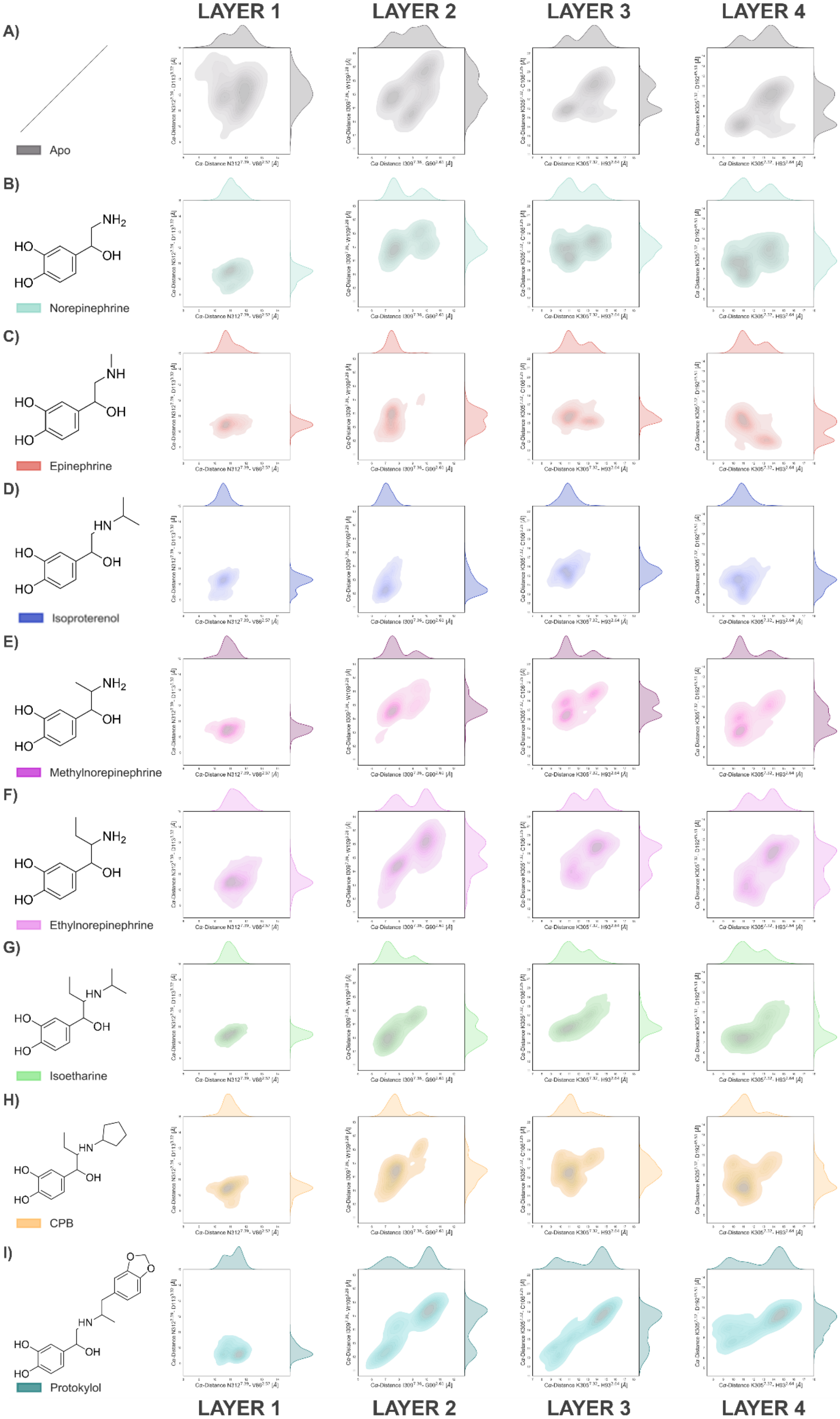

LAYER 1
LAYER 2
LAYER 3
LAYER 4
A)
Apo
Cα-Distance $N312^{7.39}$- $D113^{3.32}$ [Å]
Cα-Distance $N312^{7.39}$- $V86^{2.57}$ [Å]
Cα-Distance $I309^{7.36}$- $W109^{3.28}$ [Å]
Cα-Distance $I309^{7.36}$- $G90^{2.61}$ [Å]
Cα-Distance $K305^{7.32}$- $C106^{3.25}$ [Å]
Cα-Distance $K305^{7.32}$- $H93^{2.64}$ [Å]
Cα-Distance $K305^{7.32}$- $D192^{45.51}$ [Å]
Cα-Distance $K305^{7.32}$- $H93^{2.64}$ [Å]
B)
$NH_2$
HO
OH
HO
Norepinephrine
Cα-Distance $N312^{7.39}$- $D113^{3.32}$ [Å]
Cα-Distance $N312^{7.39}$- $V86^{2.57}$ [Å]
Cα-Distance $I309^{7.36}$- $W109^{3.28}$ [Å]
Cα-Distance $I309^{7.36}$- $G90^{2.61}$ [Å]
Cα-Distance $K305^{7.32}$- $C106^{3.25}$ [Å]
Cα-Distance $K305^{7.32}$- $H93^{2.64}$ [Å]
Cα-Distance $K305^{7.32}$- $D192^{45.51}$ [Å]
Cα-Distance $K305^{7.32}$- $H93^{2.64}$ [Å]
C)
NH
HO
OH
HO
Epinephrine
Cα-Distance $N312^{7.39}$- $D113^{3.32}$ [Å]
Cα-Distance $N312^{7.39}$- $V86^{2.57}$ [Å]
Cα-Distance $I309^{7.36}$- $W109^{3.28}$ [Å]
Cα-Distance $I309^{7.36}$- $G90^{2.61}$ [Å]
Cα-Distance $K305^{7.32}$- $C106^{3.25}$ [Å]
Cα-Distance $K305^{7.32}$- $H93^{2.64}$ [Å]
Cα-Distance $K305^{7.32}$- $D192^{45.51}$ [Å]
Cα-Distance $K305^{7.32}$- $H93^{2.64}$ [Å]
D)
HN
HO
OH
HO
Isoproterenol
Cα-Distance $N312^{7.39}$- $D113^{3.32}$ [Å]
Cα-Distance $N312^{7.39}$- $V86^{2.57}$ [Å]
Cα-Distance $I309^{7.36}$- $W109^{3.28}$ [Å]
Cα-Distance $I309^{7.36}$- $G90^{2.61}$ [Å]
Cα-Distance $K305^{7.32}$- $C106^{3.25}$ [Å]
Cα-Distance $K305^{7.32}$- $H93^{2.64}$ [Å]
Cα-Distance $K305^{7.32}$- $D192^{45.51}$ [Å]
Cα-Distance $K305^{7.32}$- $H93^{2.64}$ [Å]
E)
$NH_2$
HO
OH
HO
Methylnorepinephrine
Cα-Distance $N312^{7.39}$- $D113^{3.32}$ [Å]
Cα-Distance $N312^{7.39}$- $V86^{2.57}$ [Å]
Cα-Distance $I309^{7.36}$- $W109^{3.28}$ [Å]
Cα-Distance $I309^{7.36}$- $G90^{2.61}$ [Å]
Cα-Distance $K305^{7.32}$- $C106^{3.25}$ [Å]
Cα-Distance $K305^{7.32}$- $H93^{2.64}$ [Å]
Cα-Distance $K305^{7.32}$- $D192^{45.51}$ [Å]
Cα-Distance $K305^{7.32}$- $H93^{2.64}$ [Å]
F)
$NH_2$
HO
OH
HO
Ethylnorepinephrine
Cα-Distance $N312^{7.39}$- $D113^{3.32}$ [Å]
Cα-Distance $N312^{7.39}$- $V86^{2.57}$ [Å]
Cα-Distance $I309^{7.36}$- $W109^{3.28}$ [Å]
Cα-Distance $I309^{7.36}$- $G90^{2.61}$ [Å]
Cα-Distance $K305^{7.32}$- $C106^{3.25}$ [Å]
Cα-Distance $K305^{7.32}$- $H93^{2.64}$ [Å]
Cα-Distance $K305^{7.32}$- $D192^{45.51}$ [Å]
Cα-Distance $K305^{7.32}$- $H93^{2.64}$ [Å]
G)
HN
HO
OH
HO
Isoetharine
Cα-Distance $N312^{7.39}$- $D113^{3.32}$ [Å]
Cα-Distance $N312^{7.39}$- $V86^{2.57}$ [Å]
Cα-Distance $I309^{7.36}$- $W109^{3.28}$ [Å]
Cα-Distance $I309^{7.36}$- $G90^{2.61}$ [Å]
Cα-Distance $K305^{7.32}$- $C106^{3.25}$ [Å]
Cα-Distance $K305^{7.32}$- $H93^{2.64}$ [Å]
Cα-Distance $K305^{7.32}$- $D192^{45.51}$ [Å]
Cα-Distance $K305^{7.32}$- $H93^{2.64}$ [Å]
H)
HN
HO
OH
HO
CPB
Cα-Distance $N312^{7.39}$- $D113^{3.32}$ [Å]
Cα-Distance $N312^{7.39}$- $V86^{2.57}$ [Å]
Cα-Distance $I309^{7.36}$- $W109^{3.28}$ [Å]
Cα-Distance $I309^{7.36}$- $G90^{2.61}$ [Å]
Cα-Distance $K305^{7.32}$- $C106^{3.25}$ [Å]
Cα-Distance $K305^{7.32}$- $H93^{2.64}$ [Å]
Cα-Distance $K305^{7.32}$- $D192^{45.51}$ [Å]
Cα-Distance $K305^{7.32}$- $H93^{2.64}$ [Å]
I)
O
O
HN
HO
OH
HO
Protokylol
Cα-Distance $N312^{7.39}$- $D113^{3.32}$ [Å]
Cα-Distance $N312^{7.39}$- $V86^{2.57}$ [Å]
Cα-Distance $I309^{7.36}$- $W109^{3.28}$ [Å]
Cα-Distance $I309^{7.36}$- $G90^{2.61}$ [Å]
Cα-Distance $K305^{7.32}$- $C106^{3.25}$ [Å]
Cα-Distance $K305^{7.32}$- $H93^{2.64}$ [Å]
Cα-Distance $K305^{7.32}$- $D192^{45.51}$ [Å]
Cα-Distance $K305^{7.32}$- $H93^{2.64}$ [Å]
LAYER 1
LAYER 2
LAYER 3
LAYER 4

**Supplementary Figure 12. Analysis of binding pocket contractility.** The analyzed binding pocket region is constituted of TM2, TM3 and TM7 and ECL2. Layers were assigned relative to position of lipophilic extension moieties. Layer 1: Cα-distances N3127.39-D1133.32 and N3127.39-V862.57. Layer 2: Cα-distances I3097.36-W1093.28 and I3097.36-G902.61. Layer 3: Cα-distances K3057.32-C1063.25 and K3057.32-H932.64. Layer 4: Cα-distances K3057.32-D19245.51 and K3057.32-H932.64. Distances were calculated with VMD 1.9.3 throughout the MD simulations and analyzed as joint distributions. Frames from all independent replicate simulations were pooled for A) Apo, B) Norepinephrine, C) Epinephrine, D) Isoproterenol, E) Methylnorepinephrine, F) Ethylnorepinephrine, G) Isoetherine, H) CPB, I) Protokylol and the resulting conformational distributions were visualized using two-dimensional kernel density estimation (KDE). One-dimensional marginal KDEs show the corresponding individual distance distributions.

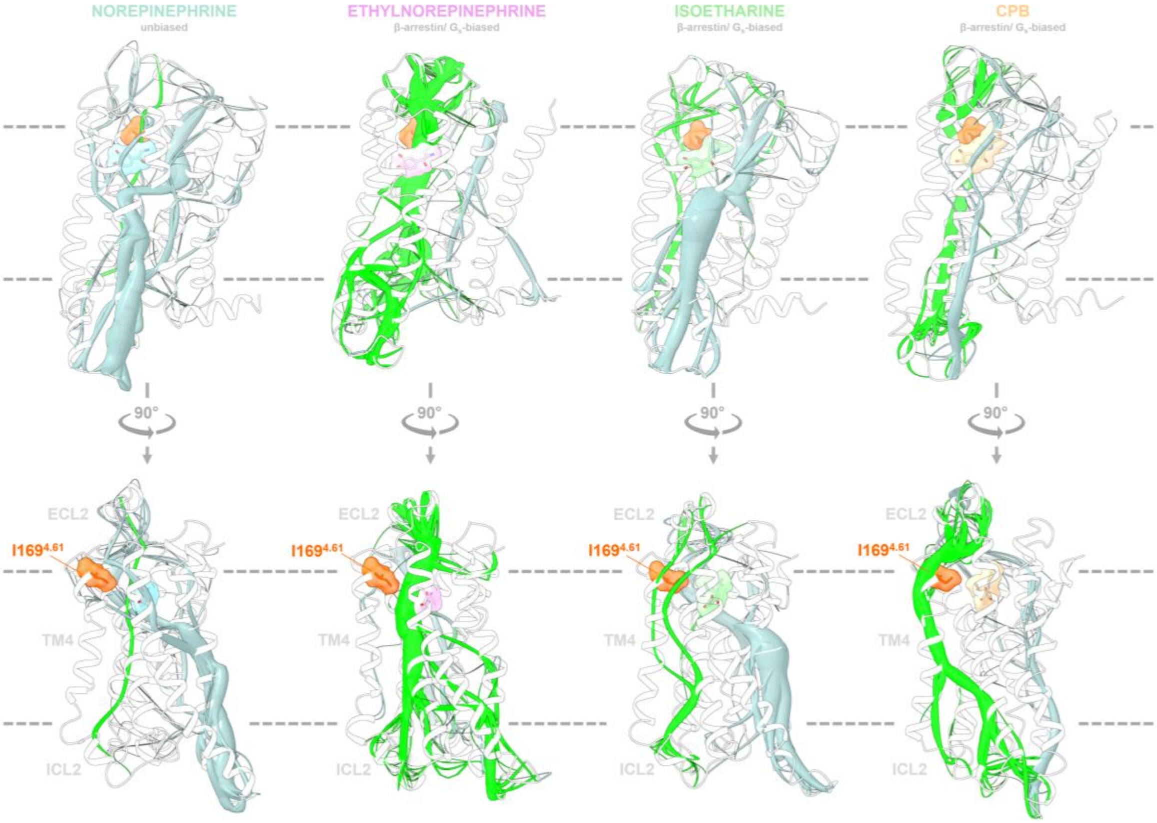


**Supplementary Figure 13. Allosteric communication pathway clusters** analyzed with MD-Path for Norepinephrine, Ethylnorepinephrine, Isoetharine and Cyclopentylbutanephrine. Every system is shown in front view and side view. Snapshot of receptor and ligands, shown with molecular surface, of 100th frame is displayed. For clarity, pathways with radius smaller than 30% of maximum radius observed per MD-Path run were removed. I1694.61, colored orange, is shown with molecular surface. Molecular graphics were created with UCSF ChimeraX, developed by the Resource for Biocomputing, Visualization, and Informatics at the University of California, San Francisco

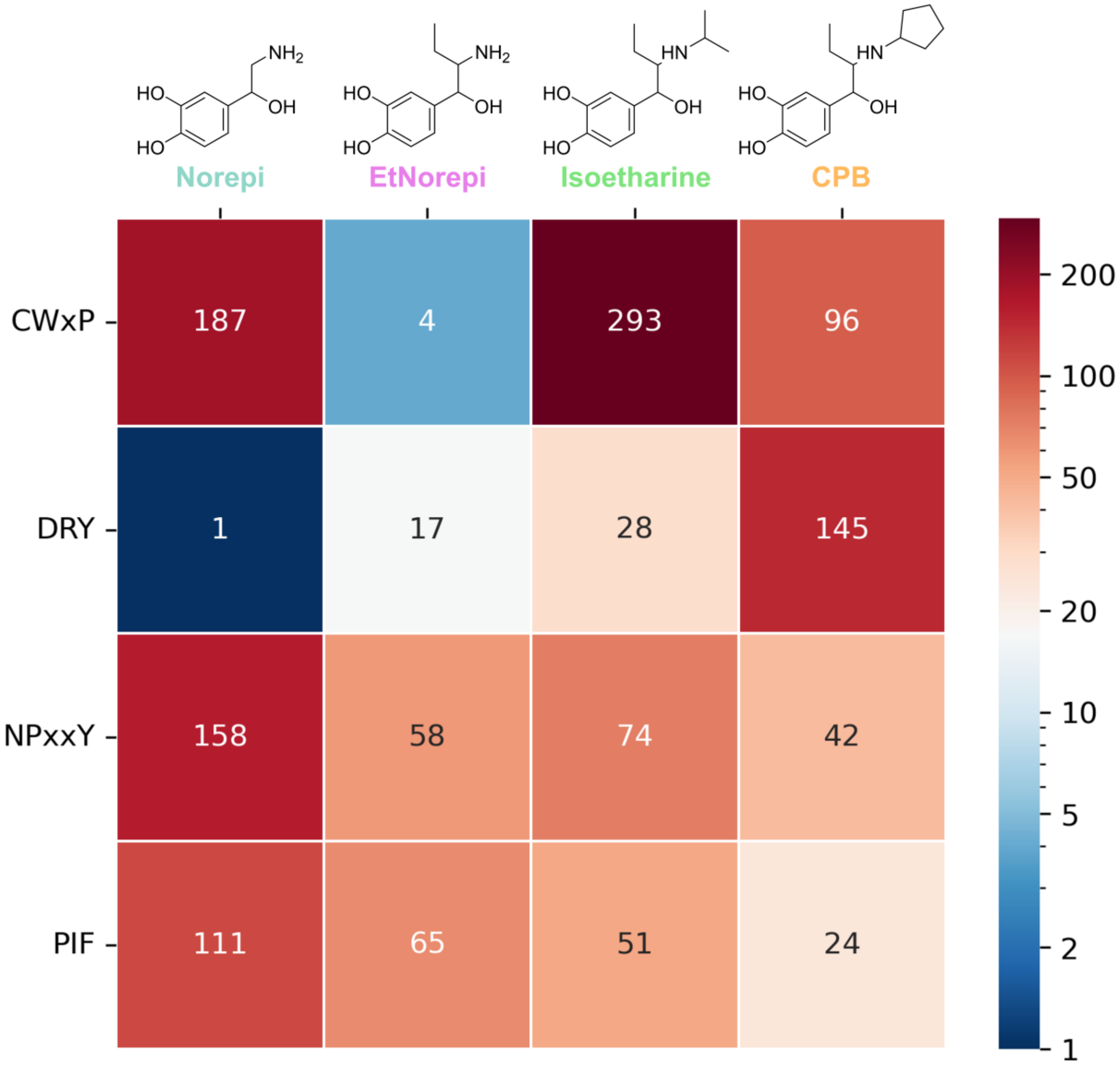


**Supplementary Figure 14. Participation count of class A GPCR conserved motifs in top 500 allosteric communication pathways analyzed with MD-Path** for Norepinephrine, Ethylnorepinephrine, Isoetharine, CPB.

### 1.1 Supplementary Tables

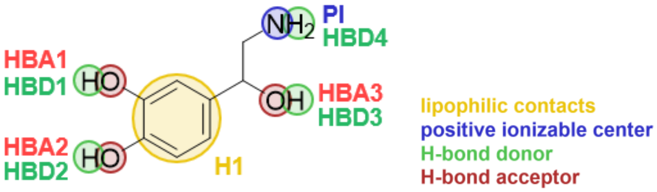


**Supplementary Table 1. Dynophore feature occurrence [%] of norepinephrine in β2-adrenoceptor simulation**. Occurrences of below a threshold of 5% were removed.

| Feature | Residue | Simulation | | | | | | | | | |
|---|---|---|---|---|---|---|---|---|---|---|---|
| | | **1** | **2** | **3** | **4** | **5** | **6** | **7** | **8** | **9** | **10** |
| **H1** | $V114^{3.33}$ | 100,00 | 100,00 | 100,00 | 100,00 | 99,60 | 100,00 | 100,00 | 100,00 | 100,00 | 100,00 |
| | $V117^{3.36}$ | 95,91 | 99,50 | 97,41 | 100,00 | 95,31 | 94,02 | 98,60 | 98,21 | 98,40 | 99,60 |
| | $F193^{45.42}$ | 27,82 | 33,60 | - | 16,95 | 7,18 | 11,67 | 10,97 | - | 9,27 | 16,95 |
| | $F289^{6.51}$ | 38,68 | 63,81 | 66,50 | 62,71 | 48,95 | 25,62 | 82,15 | 52,24 | 18,94 | 53,04 |
| | $F290^{6.52}$ | 99,40 | 99,30 | 98,90 | 99,60 | 97,41 | 98,40 | 99,70 | 99,60 | 97,81 | 99,80 |
| **HBA3** | $N312^{7.39}$ | 6,78 | 97,01 | 8,08 | 90,83 | 8,57 | 53,64 | 91,13 | 23,73 | - | 6,88 |
| | $Y316^{7.43}$ | - | 54,84 | - | 26,02 | - | 22,73 | - | - | - | - |
| **HBA1** | $S203^{5.42}$ | 88,43 | 91,13 | 84,65 | 95,81 | 35,89 | 96,01 | 95,81 | 81,95 | 93,52 | 91,43 |
| | $S204^{5.43}$ | 6,38 | 11,17 | 6,58 | - | - | 5,68 | - | - | 5,98 | 9,97 |
| | $N293^{6.55}$ | 65,20 | 68,20 | 44,37 | 81,46 | 22,73 | 74,18 | 54,04 | 19,54 | 50,95 | 70,99 |
| **HBA2** | $S203^{5.42}$ | - | 8,67 | 16,95 | - | 5,18 | - | 5,88 | 18,64 | 9,07 | 5,98 |
| | $S204^{5.43}$ | - | - | 5,58 | - | - | - | - | - | - | - |
| | $S207^{5.46}$ | 79,16 | 79,56 | 64,11 | 94,12 | 55,53 | 97,41 | 94,52 | 39,08 | 86,54 | 78,27 |
| **HBD4** | $D113^{3.32}$ | 89,43 | 84,65 | 94,82 | 80,76 | 94,62 | 86,34 | 94,12 | 97,81 | 93,02 | 86,24 |
| | $N312^{7.39}$ | 86,04 | 99,50 | 94,92 | 98,11 | 91,33 | 94,82 | 91,82 | 94,92 | 93,02 | 84,55 |
| | $Y316^{7.43}$ | - | 51,35 | 9,37 | 26,62 | - | 23,63 | 5,78 | 5,88 | - | 9,17 |
| **HBD3** | $D113^{3.32}$ | 11,47 | 99,40 | 71,29 | 93,12 | 70,29 | 76,07 | 98,60 | 85,54 | 55,83 | 22,73 |
| | $N312^{7.39}$ | 84,65 | - | 11,67 | 9,07 | 15,45 | 25,02 | 5,38 | 7,78 | 12,36 | 70,09 |
| | $Y316^{7.43}$ | - | 44,97 | - | 19,64 | - | 17,25 | - | - | - | - |
| **HBD1** | $S203^{5.42}$ | 45,46 | 64,91 | 50,25 | 52,34 | 37,59 | 51,15 | 51,94 | 55,23 | 65,90 | 47,86 |
| | $S204^{5.43}$ | 8,77 | 22,13 | 11,96 | 6,88 | - | 10,47 | 9,07 | - | 9,97 | 15,15 |
| **HBD2** | $T118^{3.37}$ | - | - | - | - | 12,86 | - | - | - | - | - |
| | $S203^{5.42}$ | - | - | 8,77 | - | 35,00 | - | - | - | - | - |
| | $S204^{5.43}$ | - | - | 5,18 | - | - | - | - | - | - | - |
| | $S207^{5.46}$ | 70,19 | 81,66 | 85,44 | 75,27 | 44,57 | 85,04 | 78,07 | 72,48 | 87,94 | 77,17 |
| **PI** | $D113^{3.32}$ | 100,00 | 100,00 | 100,00 | 100,00 | 100,00 | 100,00 | 100,00 | 100,00 | 100,00 | 100,00 |
| | $F193^{45.42}$ | 26,72 | 22,73 | - | 21,93 | - | 26,92 | 12,36 | 5,68 | - | 5,48 |

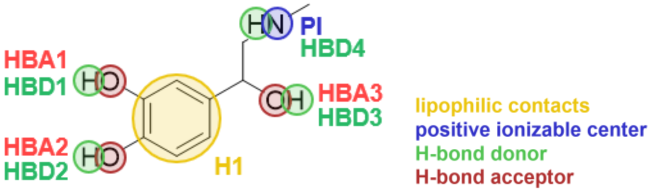


**Supplementary Table 2. Dynophore feature occurrence [%] of epinephrine in $β_2$-adrenoceptor simulation.** Occurrences of below a threshold of 5% were removed.

| Feature | Residue | Simulation | | |
|---|---|---|---|---|
| | | **1** | **2** | **3** |
| **H1** | $V114^{3.33}$ | 100,00 | 100,00 | 99,80 |
| | $V117^{3.36}$ | 99,60 | 96,01 | 95,81 |
| | $F290^{6.52}$ | 99,70 | 99,50 | 95,71 |
| **HBA2** | $S203^{5.42}$ | - | 11,67 | 9,07 |
| | $S207^{5.46}$ | 84,35 | 75,47 | 54,44 |
| **HBA1** | $S203^{5.42}$ | 95,31 | 72,38 | 98,01 |
| | $S207^{5.46}$ | - | 18,64 | - |
| | $N293^{6.55}$ | 69,09 | 58,13 | 81,26 |
| **HBA3** | $N312^{7.39}$ | 96,21 | 56,43 | 70,59 |
| | $Y316^{7.43}$ | 55,73 | 13,46 | 17,55 |
| **HBD4** | $D113^{3.32}$ | 95,51 | 91,23 | 95,61 |
| | $N312^{7.39}$ | 99,60 | 97,71 | 95,81 |
| | $Y316^{7.43}$ | 81,66 | 28,12 | 38,98 |
| **HBD2** | $S203^{5.42}$ | - | 10,47 | - |
| | $S207^{5.46}$ | 61,81 | 69,19 | 77,67 |
| **HBD1** | $V114^{3.33}$ | - | 10,07 | - |
| | $T118^{3.37}$ | - | 5,88 | - |
| | $S203^{5.42}$ | 24,33 | 27,92 | 46,06 |
| | $S204^{5.43}$ | - | 6,08 | - |
| | $S207^{5.46}$ | - | 12,96 | - |
| **HBD3** | $D113^{3.32}$ | 98,31 | 88,93 | 92,22 |
| | $N312^{7.39}$ | - | 8,97 | - |
| | $Y316^{7.43}$ | 45,66 | 10,97 | 10,87 |
| **PI** | $D113^{3.32}$ | 100,00 | 100,00 | 100,00 |
| | $F193^{45.52}$ | 40,28 | 19,04 | 73,28 |

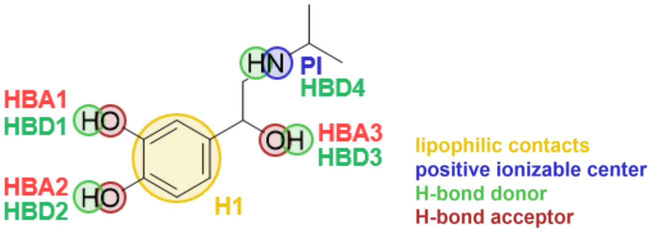


**Supplementary Table 3. Dynophore feature occurrence [%] of isoproterenol in β2-adrenoceptor simulation.** Occurrences of below a threshold of 5% were removed.

| Feature | Residue | Simulation | | |
| --- | --- | --- | --- | --- |
| | | **1** | **2** | **3** |
| **H1** | $V114^{3.33}$ | 99,90 | 99,20 | 72,98 |
| | $V117^{3.36}$ | 97,01 | 92,42 | 31,31 |
| | $F289^{6.51}$ | 30,11 | 24,23 | 92,12 |
| | $F290^{6.52}$ | 99,90 | 99,40 | 63,21 |
| **HBA1** | $S203^{5.42}$ | 97,31 | 87,54 | 53,14 |
| | $S204^{5.43}$ | 8,77 | 8,28 | - |
| | $S207^{5.46}$ | - | - | 6,28 |
| | $N293^{6.55}$ | 68,00 | 60,92 | 14,16 |
| **HBA2** | $S203^{5.42}$ | - | 7,08 | 32,70 |
| | $S207^{5.46}$ | 92,12 | 71,88 | 28,81 |
| | $N293^{6.55}$ | - | - | 22,13 |
| **HBA3** | $N312^{7.39}$ | 83,65 | 97,41 | 47,46 |
| | $Y316^{7.43}$ | 39,48 | 12,96 | 6,38 |
| **HBD1** | $S203^{5.42}$ | 25,42 | 41,48 | 37,09 |
| | $S204^{5.43}$ | 10,77 | 9,07 | - |
| | $N293^{6.55}$ | - | - | 13,56 |
| **HBD2** | $S203^{5.42}$ | - | 5,78 | 41,08 |
| | $S207^{5.46}$ | 74,18 | 61,02 | 28,71 |
| **HBD3** | $D113^{3.32}$ | 97,21 | 97,51 | 73,98 |
| | $N312^{7.39}$ | 8,67 | - | - |
| | $Y316^{7.43}$ | 34,60 | 8,08 | 6,88 |
| **HBD4** | $D113^{3.32}$ | 97,21 | 95,71 | 98,80 |
| | $N312^{7.39}$ | 99,90 | 100,00 | 99,90 |
| | $Y316^{7.43}$ | 81,26 | 56,43 | 39,08 |
| **PI** | $D113^{3.32}$ | 100,00 | 100,00 | 100,00 |
| | $F193^{45.52}$ | 28,22 | 61,62 | 5,08 |

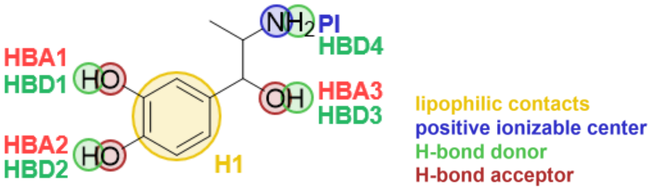


**Supplementary Table 4. Dynophore feature occurrence [%] of methylnorepinephrine in β2-adrenoceptor simulation.** Occurrences of below a threshold of 5% were removed

| Feature | Residue | Simulation | | |
|---|---|---|---|---|
| | | **1** | **2** | **3** |
| **H1** | $V114^{3.33}$ | 99,90 | 100,00 | 94,52 |
| | $V117^{3.36}$ | 99,50 | 99,60 | 99,70 |
| | $F289^{6.51}$ | 51,94 | 63,71 | 40,98 |
| | $F290^{6.52}$ | 99,80 | 99,70 | 97,01 |
| **HBA1** | $S203^{5.42}$ | 91,03 | 91,13 | 80,16 |
| | $S204^{5.43}$ | 10,97 | 12,16 | 7,38 |
| | $N293^{6.55}$ | 72,38 | 47,46 | 57,73 |
| **HBA2** | $S203^{5.42}$ | 5,08 | - | 7,08 |
| | $S207^{5.46}$ | 96,71 | 90,73 | 48,35 |
| **HBA3** | $N312^{7.39}$ | 10,77 | 71,88 | 60,62 |
| | $Y316^{7.43}$ | - | 15,55 | 56,63 |
| **HBD1** | $S203^{5.42}$ | 60,02 | 64,51 | 45,66 |
| | $S204^{5.43}$ | 18,05 | 11,57 | 7,28 |
| **HBD2** | $T118^{3.37}$ | - | - | 13,26 |
| | $S203^{5.42}$ | - | - | 22,73 |
| | $S207^{5.46}$ | 81,75 | 71,78 | 40,88 |
| **HBD3** | $D113^{3.32}$ | 14,36 | 73,58 | 59,52 |
| | $N312^{7.39}$ | 69,19 | 27,02 | 41,87 |
| | $Y316^{7.43}$ | - | 13,66 | 40,28 |
| **HBD4** | $D113^{3.32}$ | 88,33 | 78,27 | 87,74 |
| | $N312^{7.39}$ | 91,72 | 96,91 | 93,32 |
| | $Y316^{7.43}$ | - | 9,97 | 49,45 |
| **PI** | $D113^{3.32}$ | 100,00 | 100,00 | 100,00 |
| | $F193^{45.52}$ | 12,36 | 11,47 | 14,76 |

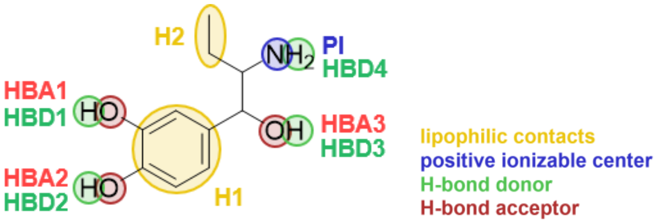


**Supplementary Table 5. Dynophore feature occurrence [%] of ethylnorepinephrine in β2-adrenoceptor simulation.** Occurrences of below a threshold of 5% were removed

| Feature | Residue | Simulation | | | | | | | | | |
|---|---|---|---|---|---|---|---|---|---|---|---|
| | | **1** | **2** | **3** | **4** | **5** | **6** | **7** | **8** | **9** | **10** |
| **H1** | $V114^{3.33}$ | 98,80 | 100,00 | 100,00 | 88,43 | 100,00 | 99,90 | 100,00 | 100,00 | 100,00 | 96,31 |
| | $V117^{3.36}$ | 44,07 | 99,40 | 97,71 | 35,29 | 75,47 | 59,82 | 62,01 | 76,87 | 70,29 | 14,96 |
| | $F193^{45.42}$ | 39,08 | - | - | 18,84 | - | 21,24 | - | - | - | 8,57 |
| | $F289^{6.51}$ | 32,30 | 60,82 | 56,43 | 60,22 | 43,27 | 50,85 | 42,47 | 50,95 | 39,78 | 47,96 |
| | $F290^{6.52}$ | 72,18 | 99,30 | 96,01 | 85,14 | 99,90 | 97,41 | 91,33 | 97,21 | 88,33 | 89,93 |
| **H2** | $W109^{3.28}$ | - | - | - | - | - | - | - | - | 14,56 | - |
| | $T110^{3.29}$ | 94,12 | 66,40 | 99,20 | 49,65 | 72,38 | 99,50 | 48,06 | 17,85 | 97,21 | 9,17 |
| | $V114^{3.33}$ | 91,72 | 47,66 | 87,54 | 52,44 | 65,20 | 95,81 | 46,06 | 24,23 | 84,35 | 6,88 |
| | $I169^{4.61}$ | 15,35 | 23,33 | 34,70 | 15,85 | 6,88 | 15,75 | 12,66 | - | 5,98 | - |
| | $F193^{45.42}$ | 100,00 | 100,00 | - | 86,64 | 94,52 | 99,80 | 98,31 | 97,01 | 99,80 | 51,55 |
| | T195 | - | - | 88,33 | - | - | - | - | - | - | - |
| | $F289^{6.51}$ | - | - | - | 28,61 | 14,46 | - | 35,79 | 59,02 | - | 77,37 |
| | $Y308^{7.35}$ | - | - | - | - | 18,44 | - | 24,53 | 65,70 | 9,17 | 83,85 |
| | $I309^{7.36}$ | - | - | - | - | 6,18 | - | - | 9,17 | 13,96 | 51,05 |
| **HBA1** | T195 | 13,56 | - | - | - | - | - | - | - | - | - |
| | $S203^{5.42}$ | 34,70 | 91,33 | 74,38 | 38,58 | 92,72 | 81,36 | 57,63 | 77,87 | 98,11 | 15,85 |
| | $S204^{5.43}$ | - | 5,68 | 9,67 | - | 5,08 | 6,58 | 6,18 | 19,94 | - | - |
| | $N293^{6.55}$ | 38,78 | 60,02 | 62,01 | 5,78 | 62,91 | 64,31 | 39,18 | 48,95 | 70,99 | 51,15 |
| **HBA2** | $S203^{5.42}$ | 24,03 | - | 23,63 | 31,31 | 5,28 | 12,56 | 7,18 | 18,94 | - | 7,18 |
| | $S204^{5.43}$ | - | - | - | 9,57 | - | - | - | 7,08 | - | - |
| | $S207^{5.46}$ | 23,63 | 76,07 | 27,12 | 12,16 | 79,16 | 69,49 | 41,18 | 84,65 | 89,53 | - |
| **HBA3** | $N312^{7.39}$ | 24,73 | 91,63 | 98,50 | 51,45 | 34,30 | 23,93 | 73,78 | 36,29 | 82,45 | 85,54 |
| | $Y316^{7.43}$ | 6,38 | 18,44 | 70,39 | 6,88 | - | - | 11,96 | 49,15 | 5,08 | - |
| **HBD1** | $V114^{3.33}$ | - | - | - | 12,66 | - | - | - | - | - | - |
| | $S203^{5.42}$ | 21,24 | 28,41 | 62,71 | 22,43 | 30,71 | 44,87 | 34,10 | 63,81 | 18,34 | 7,48 |
| | $S204^{5.43}$ | - | - | 11,86 | - | - | 11,86 | - | 25,72 | - | - |
| | $N293^{6.55}$ | 8,77 | - | - | - | - | - | - | - | - | - |
| | $Y308^{7.35}$ | 6,58 | - | - | - | - | - | - | - | - | - |
| **HBD2** | $T118^{3.37}$ | - | - | - | - | - | - | 8,37 | - | - | - |
| | $S203^{5.42}$ | 10,07 | - | 31,90 | 52,24 | - | - | 25,22 | 9,67 | - | - |
| | $S204^{5.43}$ | - | - | - | 10,67 | - | - | - | 6,98 | - | - |
| | $S207^{5.46}$ | 20,24 | 50,95 | 16,45 | 8,28 | 66,00 | 67,20 | 41,77 | 70,19 | 68,69 | - |
| **HBD3** | $D113^{3.32}$ | 11,67 | 92,22 | 99,50 | 11,07 | 49,05 | 47,86 | 81,06 | 44,97 | 92,52 | 90,83 |
| | $N312^{7.39}$ | 35,09 | 7,98 | 10,87 | - | 58,13 | 41,38 | 8,67 | 51,84 | 15,95 | - |
| | $Y316^{7.43}$ | 6,08 | 14,46 | 27,72 | 6,38 | - | - | 9,77 | 49,15 | 5,28 | - |
| **HBD4** | $D113^{3.32}$ | 94,02 | 89,23 | 92,72 | 93,12 | 88,63 | 78,86 | 90,43 | 86,24 | 90,33 | 95,71 |
| | $N312^{7.39}$ | 42,67 | 98,60 | 96,41 | 17,05 | 83,05 | 45,36 | 88,63 | 67,70 | 95,91 | 9,77 |
| | $Y316^{7.43}$ | 7,88 | 14,96 | 49,95 | 8,87 | - | - | 14,86 | 47,46 | 6,88 | - |

| Feature | Residue | Simulation | | | | | | | | | |
|---|---|---|---|---|---|---|---|---|---|---|---|
| | | **1** | **2** | **3** | **4** | **5** | **6** | **7** | **8** | **9** | **10** |
| **PI** | $D113^{3.32}$ | 100,00 | 100,00 | 100,00 | 100,00 | 100,00 | 100,00 | 100,00 | 100,00 | 100,00 | 100,00 |
| | $F193^{45.42}$ | - | - | - | - | - | 11,07 | - | - | - | 18,15 |

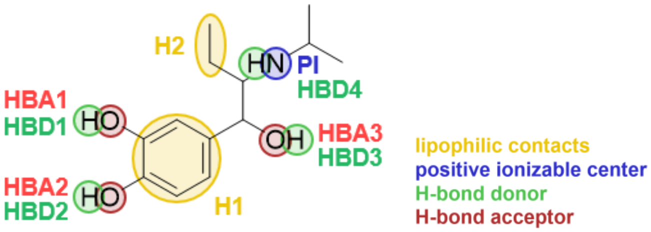


^

**Supplementary Table 6. Dynophore feature occurrence [%] of Isoetharine in β2-adrenoceptor simulation.** Occurrences of below a threshold of 5% were removed

| | | Simulation | | | | | | | | | |
|---|---|---|---|---|---|---|---|---|---|---|---|
| **Feature** | **Residue** | **1** | **2** | **3** | **4** | **5** | **6** | **7** | **8** | **9** | **10** |
| **H1** | $V114^{3.33}$ | 98,60 | 98,60 | 99,60 | 92,82 | 100,00 | 100,00 | 99,80 | 99,60 | 99,70 | 98,60 |
| | $V117^{3.36}$ | 100,00 | 100,00 | 97,51 | 99,90 | 96,61 | 99,50 | 99,60 | 99,50 | 98,80 | 99,20 |
| | $F289^{6.51}$ | 76,77 | 76,77 | 26,32 | 18,94 | 63,91 | 30,21 | 63,51 | 37,19 | 39,88 | 52,14 |
| | $F290^{6.52}$ | 91,53 | 91,53 | 99,40 | 71,59 | 99,50 | 99,80 | 99,30 | 99,90 | 99,20 | 99,00 |
| **H2** | $T110^{3.29}$ | 96,11 | 96,11 | 98,31 | 27,62 | 94,62 | 98,11 | 98,50 | 49,85 | 97,71 | 89,83 |
| | $V114^{3.33}$ | 100,00 | 100,00 | 100,00 | 99,20 | 99,80 | 99,20 | 100,00 | 99,80 | 99,80 | 99,70 |
| | $I169^{4.61}$ | 22,63 | 22,63 | 74,18 | 21,73 | 29,31 | 39,78 | 18,84 | - | 78,86 | 13,56 |
| | $F193^{45.42}$ | 100,00 | 100,00 | 100,00 | 99,10 | 100,00 | 100,00 | 99,90 | 99,40 | 100,00 | 100,00 |
| **HBA1** | $S203^{5.42}$ | 58,72 | 58,72 | 96,51 | 40,88 | 79,56 | 77,87 | 86,04 | 84,65 | 96,61 | 86,84 |
| | $S204^{5.43}$ | - | - | - | - | - | - | - | 27,12 | 5,08 | 10,97 |
| | $N293^{6.55}$ | 50,55 | 50,55 | 74,08 | 23,33 | 63,11 | 53,64 | 56,83 | 41,38 | 73,88 | 60,92 |
| **HBA2** | $T118^{3.37}$ | - | - | - | 6,68 | - | - | - | - | - | - |
| | $S203^{5.42}$ | - | - | - | - | - | - | - | 6,68 | - | - |
| | $S207^{5.46}$ | 32,40 | 32,40 | 88,53 | 29,21 | 39,38 | 65,40 | 80,16 | 49,35 | 92,22 | 80,46 |
| **HBA3** | $N312^{7.39}$ | 97,31 | 97,31 | 99,00 | 98,80 | 80,06 | 45,36 | 94,82 | 98,11 | 99,00 | 98,31 |
| | $Y316^{7.43}$ | 80,36 | 80,36 | 19,54 | 36,99 | - | - | 31,70 | 20,54 | 21,93 | 39,98 |
| **HBD1** | $S203^{5.42}$ | 8,18 | 8,18 | 24,23 | 14,16 | 17,55 | 31,11 | 29,11 | 59,02 | 20,64 | 26,82 |
| | $S204^{5.43}$ | - | - | 5,78 | - | - | - | - | 24,13 | - | 8,57 |
| **HBD2** | $T118^{3.37}$ | 20,44 | 20,44 | - | 55,13 | 8,77 | - | 7,28 | - | - | 6,08 |
| | $S203^{5.42}$ | - | - | - | - | 5,38 | - | 12,26 | - | - | - |
| | $S207^{5.46}$ | 23,53 | 23,53 | 69,29 | 23,83 | 25,12 | 48,75 | 60,82 | 35,19 | 66,00 | 58,33 |
| **HBD3** | $D113^{3.32}$ | 97,91 | 97,91 | 99,40 | 95,71 | 93,52 | 96,91 | 91,63 | 99,40 | 98,01 | 96,61 |
| | $N312^{7.39}$ | 11,76 | 11,76 | 17,85 | 19,94 | 22,13 | 57,03 | 7,18 | 13,76 | 9,97 | 9,97 |
| | $Y316^{7.43}$ | 55,23 | 55,23 | 14,46 | 15,65 | - | - | 10,17 | 12,96 | 17,65 | 31,80 |
| **HBD4** | $D113^{3.32}$ | 98,11 | 98,11 | 99,80 | 99,40 | 98,90 | 99,30 | 99,20 | 99,60 | 99,30 | 99,10 |
| | $N312^{7.39}$ | 99,90 | 99,90 | 99,90 | 100,00 | 99,80 | 97,31 | 99,60 | 100,00 | 99,80 | 97,91 |
| | $Y316^{7.43}$ | 88,43 | 88,43 | 55,73 | 49,15 | 21,64 | 10,37 | 31,51 | 56,23 | 56,73 | 56,93 |
| **PI** | $D113^{3.32}$ | 100,00 | 100,00 | 100,00 | 100,00 | 100,00 | 100,00 | 100,00 | 100,00 | 100,00 | 100,00 |
| | $F193^{45.42}$ | - | - | 11,67 | 29,21 | 16,85 | 11,86 | 22,13 | 62,01 | 8,67 | 22,73 |

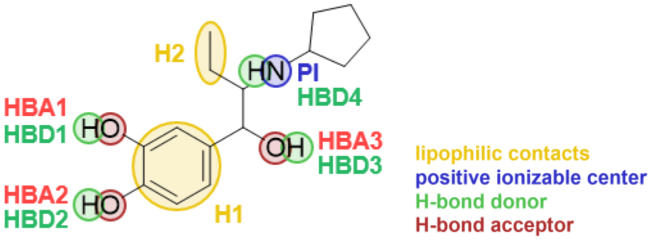


**Supplementary Table 7. Dynophore feature occurrence [%] of Cyclopentylbutanephrine in β2-adrenoceptor simulation.** Occurrences of below a threshold of 5% were removed

| | | Simulation | | | | | | | | | |
|---|---|---|---|---|---|---|---|---|---|---|---|
| **Feature** | **Residue** | **1** | **2** | **3** | **4** | **5** | **6** | **7** | **8** | **9** | **10** |
| **H1** | $V114^{3.33}$ | 100,00 | 100,00 | 100,00 | 99,70 | 100,00 | 100,00 | 100,00 | 100,00 | 100,00 | 99,90 |
| | $V117^{3.36}$ | 99,70 | 99,70 | 98,70 | 99,20 | 63,31 | 99,70 | 93,92 | 98,70 | 99,50 | 99,90 |
| | $F289^{6.51}$ | 29,21 | 36,89 | 31,51 | 41,38 | 52,34 | 86,74 | 39,68 | 49,35 | 83,55 | 65,30 |
| | $F290^{6.52}$ | 96,61 | 99,60 | 97,71 | 99,80 | 99,90 | 99,00 | 99,40 | 99,30 | 99,80 | 97,61 |
| **H2** | $T110^{3.29}$ | 98,11 | 98,80 | 99,40 | 87,34 | 97,41 | 99,40 | 94,22 | 98,90 | 99,90 | 95,71 |
| | $V114^{3.33}$ | 99,90 | 99,90 | 100,00 | 99,90 | 99,30 | 98,70 | 99,80 | 99,80 | 99,90 | 100,00 |
| | $I169^{4.61}$ | 65,50 | 44,07 | 70,49 | 16,65 | 68,89 | - | 84,85 | 67,90 | 47,96 | 27,62 |
| | $F193^{45.42}$ | 99,80 | 100,00 | 100,00 | 100,00 | 100,00 | 100,00 | 100,00 | 100,00 | 100,00 | 100,00 |
| **HBA1** | $S203^{5.42}$ | 74,98 | 81,75 | 98,70 | 85,14 | 98,01 | 84,65 | 94,62 | 96,01 | 85,24 | 75,67 |
| | $S204^{5.43}$ | 12,96 | 9,07 | 7,18 | 9,77 | - | - | 5,58 | 5,78 | - | - |
| | $N293^{6.55}$ | 49,85 | 50,45 | 81,66 | 63,91 | 77,37 | 78,66 | 71,98 | 81,26 | 71,39 | 70,69 |
| **HBA2** | $S203^{5.42}$ | - | - | - | 5,08 | - | - | - | - | - | - |
| | $S207^{5.46}$ | 73,18 | 76,17 | 92,22 | 74,38 | 88,93 | 84,85 | 82,85 | 90,03 | 82,65 | 51,65 |
| **HBA3** | $N312^{7.39}$ | 98,21 | 95,81 | 98,50 | 97,51 | 76,37 | 89,83 | 93,42 | 96,21 | 87,64 | 96,71 |
| | $Y316^{7.43}$ | 53,64 | 58,42 | - | 25,62 | - | 74,88 | 33,70 | 58,03 | 60,72 | 63,11 |
| **HBD1** | $S203^{5.42}$ | 32,20 | 30,21 | 26,02 | 28,32 | 41,67 | 9,27 | 27,02 | 25,32 | 17,05 | 21,93 |
| | $S204^{5.43}$ | 8,47 | 5,88 | 7,88 | 7,08 | 6,58 | - | - | 5,08 | - | - |
| **HBD2** | $T118^{3.37}$ | 11,96 | - | - | - | - | - | - | - | - | 14,86 |
| | $S203^{5.42}$ | 19,04 | 11,76 | - | 11,67 | - | - | - | - | - | 11,27 |
| | $S207^{5.46}$ | 44,17 | 54,74 | 70,19 | 50,65 | 81,75 | 64,71 | 53,24 | 69,39 | 61,12 | 36,59 |
| **HBD3** | $D113^{3.32}$ | 97,71 | 95,91 | 99,80 | 99,70 | 99,50 | 96,31 | 98,11 | 98,60 | 98,21 | 97,11 |
| | $N312^{7.39}$ | 9,97 | 17,55 | 15,65 | 14,06 | 16,55 | 7,08 | 18,54 | 18,05 | 13,96 | 15,55 |
| | $Y316^{7.43}$ | 30,11 | 16,75 | - | 19,14 | - | 47,16 | 24,33 | 22,63 | 33,20 | 45,66 |
| **HBD4** | $D113^{3.32}$ | 98,11 | 94,52 | 99,10 | 98,31 | 94,12 | 95,11 | 98,60 | 91,43 | 89,93 | 96,61 |
| | $N312^{7.39}$ | 100,00 | 99,80 | 100,00 | 99,90 | 99,50 | 99,60 | 99,90 | 99,90 | 98,50 | 86,14 |
| | $Y316^{7.43}$ | 60,52 | 26,72 | 41,28 | 66,60 | - | 79,36 | 53,64 | 32,80 | 53,64 | 67,10 |
| **PI** | $D113^{3.32}$ | 100,00 | 100,00 | 100,00 | 100,00 | 100,00 | 100,00 | 100,00 | 100,00 | 100,00 | 100,00 |
| | $F193^{45.42}$ | 19,14 | - | - | 11,27 | - | - | 21,93 | 12,56 | - | - |

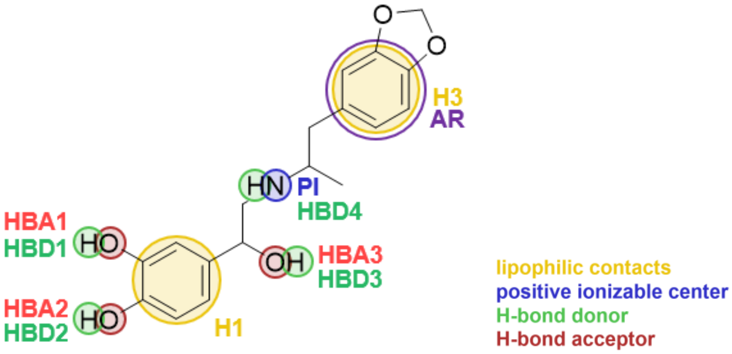


**Supplementary Table 8. Dynophore feature occurrence [%] of Protokylol in β2-adrenoceptor simulation.** Occurrences of below a threshold of 5% were removed

| Feature | Residue | Simulation | | |
|---|---|---|---|---|
| | | **1** | **2** | **3** |
| **AR** | $W109^{3.28}$ | 6,88 | - | - |
| **H1** | $V114^{3.33}$ | 99,60 | 100,00 | 100,00 |
| | $V117^{3.36}$ | 99,60 | 98,40 | 98,40 |
| | $F193^{45.52}$ | - | 27,02 | 37,99 |
| | $F289^{6.51}$ | 29,91 | 50,75 | 46,96 |
| | $F290^{6.52}$ | 99,80 | 100,00 | 100,00 |
| **H3** | $W109^{3.28}$ | 99,00 | 59,72 | 95,41 |
| | $T110^{3.29}$ | 98,31 | 72,48 | 92,62 |
| | $F193^{45.52}$ | - | 19,34 | - |
| | $I309^{7.36}$ | 99,70 | 93,52 | 99,90 |
| **HBA1** | $S203^{5.42}$ | 62,81 | 92,42 | 94,62 |
| | $S204^{5.43}$ | 5,78 | 5,48 | - |
| | $N293^{6.55}$ | 26,12 | 58,92 | 78,76 |
| **HBA2** | $S203^{5.42}$ | - | 6,28 | - |
| | $S207^{5.46}$ | 75,37 | 91,33 | 97,81 |
| **HBA3** | $N312^{7.39}$ | 94,22 | 24,03 | 38,19 |
| | $Y316^{7.43}$ | - | - | 5,88 |
| **HBD1** | $S203^{5.42}$ | 27,42 | 59,02 | 63,51 |
| | $S204^{5.43}$ | 7,28 | 11,27 | 7,68 |
| **HBD2** | $T118^{3.37}$ | 19,64 | - | - |
| | $S203^{5.42}$ | 15,25 | - | - |
| | $S207^{5.46}$ | 56,93 | 89,93 | 86,04 |
| **HBD3** | $D113^{3.32}$ | 93,32 | 60,62 | 80,66 |
| | $N312^{7.39}$ | 10,67 | 10,37 | 10,87 |
| | $Y316^{7.43}$ | - | - | 5,18 |
| **HBD4** | $D113^{3.32}$ | 98,50 | 97,81 | 98,01 |
| | $N312^{7.39}$ | 99,90 | 100,00 | 100,00 |
| | $Y316^{7.43}$ | 16,85 | 5,98 | 11,37 |
| **PI** | $D113^{3.32}$ | 100,00 | 100,00 | 100,00 |
| | $F193^{45.52}$ | 6,78 | 80,26 | 41,97 |
